# AgroDock: a cross-model docking platform uniting universal physical arbitration with agricultural target interaction prediction

**DOI:** 10.64898/2026.12.02.770827

**Authors:** Xingyu Ren, Yingchen Liu, Wenyuan Xu, Jinlei Fu, Kaiyuan Wei, He Yan, Hua Wu, Bin Zhang, Yong Wang, Zhiqing Ma, Juntao Feng

## Abstract

All-atom cofolding has improved protein–ligand docking, yet predictions on unseen targets still suffer from steric clashes, confident misplacement, and collapsed apo binding pockets. In agricultural and plant systems, scarce experimental structures worsen these errors, and metal chelation, covalent warheads, and resistance mutations exceed the scope of general scoring models. Here we present AgroDock, a two-layer docking platform that separates universal pose arbitration from domain-specific modules. Its core replaces neural confidence scores with training-free stereochemical checks and selective secondary cofolding (Protenix). Downstream adapters add local-sphere induced fit, dual-axis mutation scoring, and four mechanistic assays. Across 574 blind tests including our new AgroBench v1.0 suite, AgroDock reaches 84.4% accuracy on general targets (100.0% physical validity; +11.9 percentage points over Boltz-2) and 70.0% on agricultural holo complexes (65.9% overall), while cutting Protenix runs by 74.0%. It also leads full-coverage resistance prediction (ROC-AUC 0.692), cross-resistance reversal (67.7%), and mechanism classification (86.8%). Packaged across CPU-only and GPU tiers with an interactive browser workbench, AgroDock offers a reliable computational route for structural plant biology, resistance monitoring, and agrochemical design.

## Introduction

Predicting how small molecules bind target proteins is central to structural biology and agrochemical discovery. Over the past decade, docking methods have expanded from force-field conformational search to deep-learning rescoring, diffusion sampling, and all-atom cofolding^1–5^. Each paradigm, however, fails in characteristic ways. Classical physics engines preserve bond geometry and avoid steric overlap, but they struggle with blind pocket detection and side-chain movement^1^. Deep generative models locate binding cavities without predefined boxes. Even so, they often introduce geometric violations and lose accuracy on low-homology proteins lacking training templates^6–8^. Independent evaluations also show that cofolding ligand placement can decouple from native protein conformations, and predicted affinities remain insensitive to point mutations in the binding pocket^9,10^.

Because classical force fields and deep neural networks fail for independent reasons, combining them is more promising than simply scaling network size^2,11–13^. Current hybrid pipelines mostly chain engines sequentially or run unconstrained energy minimization. Without an objective arbiter, confident neural artifacts can overwrite valid physical poses, whereas unrestrained relaxation distorts native bond geometries. A reliable hybrid framework must route each complex selectively and reject unphysical poses before downstream analysis.

This limitation is often masked on structure-rich human drug targets, but becomes acute in crop protection and forestry research. Targets from crops, forest trees, weeds, insect pests, and fungal pathogens rarely have experimental complex structures. Researchers must therefore dock against apo crystal structures or predicted monomers. Inside a partially closed cavity, a 1–2 Å side-chain shift blocks rigid physical docking; meanwhile, low sequence identity weakens cofolding memorization^8,14^. Commercial pesticides are also smaller, more lipophilic, and poorer in hydrogen-bond donors than clinical oral drugs^15^. Their target sites frequently involve metal or heme coordination, pH-dependent ionization, conserved water bridges, transmembrane channels, or covalent warheads, where pharmaceutical scoring functions often break down^15^. Field resistance evolution and ecological safety add further needs for mutation modeling, chiral separation, and cross-species selectivity^16–18^. Yet high GPU demands, fragile input preparation, and uncalibrated scores keep many experimental plant laboratories from adopting docking routinely.

To bridge these gaps, we developed AgroDock, a physics-governed docking platform, alongside AgroBench v1.0, a homology-isolated benchmark covering binding poses, field resistance, and specialized agrochemical mechanisms. AgroDock decouples a general pose-arbitration core from downstream domain adapters. The core unifies multi-box physical search, diffusion docking, and on-demand dual cofolding under 3D spatial consensus and crystal-safe gating. Downstream adapters handle local-sphere induced fit, dual-axis resistance scoring, and four mechanistic assays. Across 574 blind tests, this design preserves stereochemical fidelity on general low-homology targets while resolving agricultural microenvironments, resistance inversions, and target selectivity without unnecessary cofolding. Available across CPU-only and GPU configurations with automated structure preparation and an interactive browser interface, AgroDock makes physics-verified structural modeling practical for experimental plant science.

## Results

### Miscalibrated confidence and independent errors limit single and naive hybrid docking

To examine why individual docking engined fail outside memorized sequence space, we tested five baselines on PoseBusters (PB-120, *n* = 120) and a non-overlapping low-homology subset (PLINDER-78, *n* = 78, drawn from PLINDER-95, *n* = 95)^6,19^. Top-1 success required symmetry-corrected heavy-atom RMSD ≤ 2.0 Å and passing all PoseBusters physical validity checks (Fig. 1a)^6,20^. AutoDock Vina and GNINA maintained near-zero geometric errors. However, their Top-1 success fell from 32.5% and 47.5% on PB-120 to 17.9% and 25.6% on PLINDER-78, with 70%– 80% of failures remaining valid but misplaced outside the pocket. DiffDock-L and InterFormer both dropped to 9.0% on PLINDER-78, and DiffDock-L violated physical checks in over 72% of predictions. All-atom cofolding with Boltz-2 reached 63.3% on PB-120, but fell to 35.9% on PLINDER-78 as misplacements and empty outputs exceeded 60% (Fig. 1a).

**Fig. 1.**
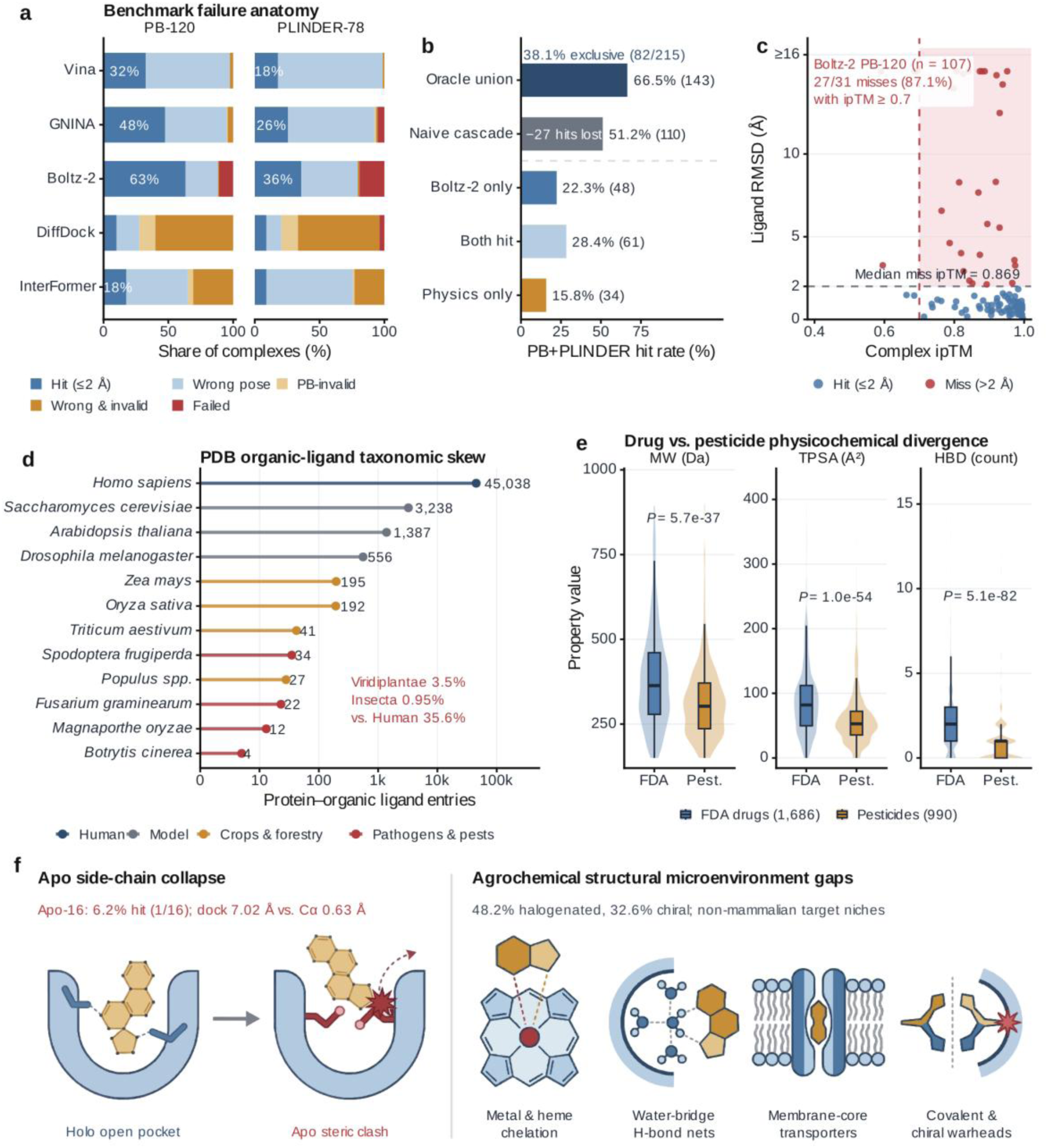
Diagnostic breakdown of single-engine docking failures and agricultural domain gaps. **a**, Outcome distributions of five external docking engines on PB-120 (*n* = 120) and low-homology PLINDER-78 (*n* = 78); Top-1 success requires symmetry-corrected RMSD ≤ 2.0 Å and passing all PoseBusters checks. **b**, Complementarity analysis on the combined public cohort (*n* = 215), comparing exclusive physics versus Boltz-2 successes, oracle union, and naive Boltz-2-first fallback. **c**, Boltz-2 interface confidence (ipTM) versus ligand RMSD on valid PB-120 predictions (*n* = 107); dashed lines mark 2.0 Å and ipTM = 0.70, shading highlights confident mispredictions, and outliers >16.0 Å are capped. **d**, Logarithmic RCSB PDB counts of 126,437 protein–organic ligand (150–900 Da) complexes across 12 representative species (plotted as log10(count + 1) with zero marked). **e**, Distribution comparison of molecular weight (MW), topological polar surface area (TPSA), and hydrogen-bond donors (HBD) between FDA drugs (*n* = 1,686) and commercial pesticides (*n* = 990) within 150–900 Da; violins show kernel density with embedded boxplots (median, interquartile range [IQR], and 1.5× IQR whiskers; two-sided Mann–Whitney U test). **f**, Schematic of apo pocket side-chain collapse (left, Apo-16) and four specialized agricultural binding microenvironments (right).

Across the full 215-complex public diagnostic set (PB-120 plus PLINDER-95, *n* = 215), physical and cofolding engines proved complementary. Exactly 38.1% (82/215) of complexes succeeded on only one side, giving an oracle union of 66.5% (Fig. 1b). Even so, a simple Boltz-2-first cascade that fell back to physics only on empty runs reached just 51.2%. Faulty cofolding poses overwrote 27 complexes solved correctly by GNINA (Fig. 1b). This regression stemmed from miscalibrated confidence metrics. Among Boltz-2 failures on PB-120 and PLINDER-95, 87.1% (27/31, median interface predicted template modeling [ipTM] score 0.869; Fig. 1c) and 97.6% (40/41; Supplementary Fig. 1b) still carried high interface confidence (ipTM ≥ 0.70). Likewise, 70.4% of AutoDock Vina failures scored below −7.0 kcal/mol, yielding an AUROC of 0.667 for failure detection (Supplementary Fig. 1a). Cascading engines without independent physical filtering therefore amplifies high-confidence neural errors^10^.

### Structural scarcity, pocket closure, and chemical divergence compound agricultural docking failures

In crop protection targets, algorithmic blind spots coincide with sparse experimental coverage. Across 126,437 protein–organic ligand (150–900 Da) complexes in the RCSB PDB (excluding solvents, ions, and buffer salts), human targets represent 35.6% (45,038 entries), compared with 3.5% for Viridiplantae and 0.95% for Insecta (Fig. 1d, Supplementary Fig. 1c)^22^. Major crops, fungal pathogens, and insect pests such as rice, maize, wheat, *Magnaporthe oryzae*, *Botrytis cinerea*, and *Nilaparvata lugens* each have between two and fewer than 200 experimental complexes. Practitioners must therefore dock into apo crystals or predicted structures, where minor side-chain constriction blocks ligand entry^14^. On 16 experimental apo–holo pairs (Apo-16), backbone shifts remained small (median Cα RMSD 0.63 Å). Yet 1–2 Å side-chain closure reduced rigid GNINA success to 6.2% (1/16, median ligand RMSD 7.02 Å; Fig. 1f left, Supplementary Fig. 1d).

Agrochemicals also differ systematically from clinical drugs in physicochemical space^15^. Comparing PubChem FDA single-ingredient drugs (*n* = 1,686) with EU/USDA commercial pesticides (*n* = 990) in the 150–900 Da range revealed lower molecular weight (MW: 302.6 versus 363.4 Da, *P* = 5.7 × 10⁻³⁷) and smaller topological polar surface area (TPSA: 52.8 versus 81.9 Å², *P* = 1.0 × 10⁻⁵⁴) for pesticides. Pesticides were also more lipophilic (cLogP 3.25 versus 2.70, *P* = 7.8 × 10⁻¹³) and carried fewer hydrogen-bond donors (HBD: 82.7% with ≤ 1 donor versus 49.5% for drugs, Fisher exact *P* = 2.2 × 10⁻⁶⁹; continuous HBD Mann–Whitney U *P* = 5.1 × 10⁻⁸²; Fig. 1e, Supplementary Fig. 1e)^23^. Moreover, 48.2% of pesticides contain halogens and 32.6% carry chiral centers, while target sites frequently rely on metal chelation, conserved waters, transmembrane pockets, or covalent warheads (Fig. 1f right)^18^. On 100 resistance mutations (Mut-100), removing crystal-dependent rescoring left eight external baselines at modest accuracy (ROC-AUC 0.557–0.718), with Boltz-2 failing to produce outputs on 31.0% of cases (Supplementary Fig. 1f).

### Physics-first arbitration and decoupled architecture resolve cross-route conflicts and pocket closure

To separate general pose arbitration from agricultural pocket and mutation modeling, AgroDock uses a two-layer architecture (Fig. 2a). Layer 1 runs three parallel sampling routes: P2Rank/GNINA multi-box search, DiffDock-L diffusion docking, and dual-engine cofolding with Boltz-2 and Protenix^21,27^. Candidate poses enter training-free 3D spatial consensus and crystal-safe refinement. Routine complexes exit via a universal bypass so domain modules never degrade general accuracy. Downstream of validated poses, Layer 2 adds an 18 Å local-sphere induced-fit module, dual-axis mutation scoring, and four mechanistic assays (Fig. 2a).

**Fig. 2.**
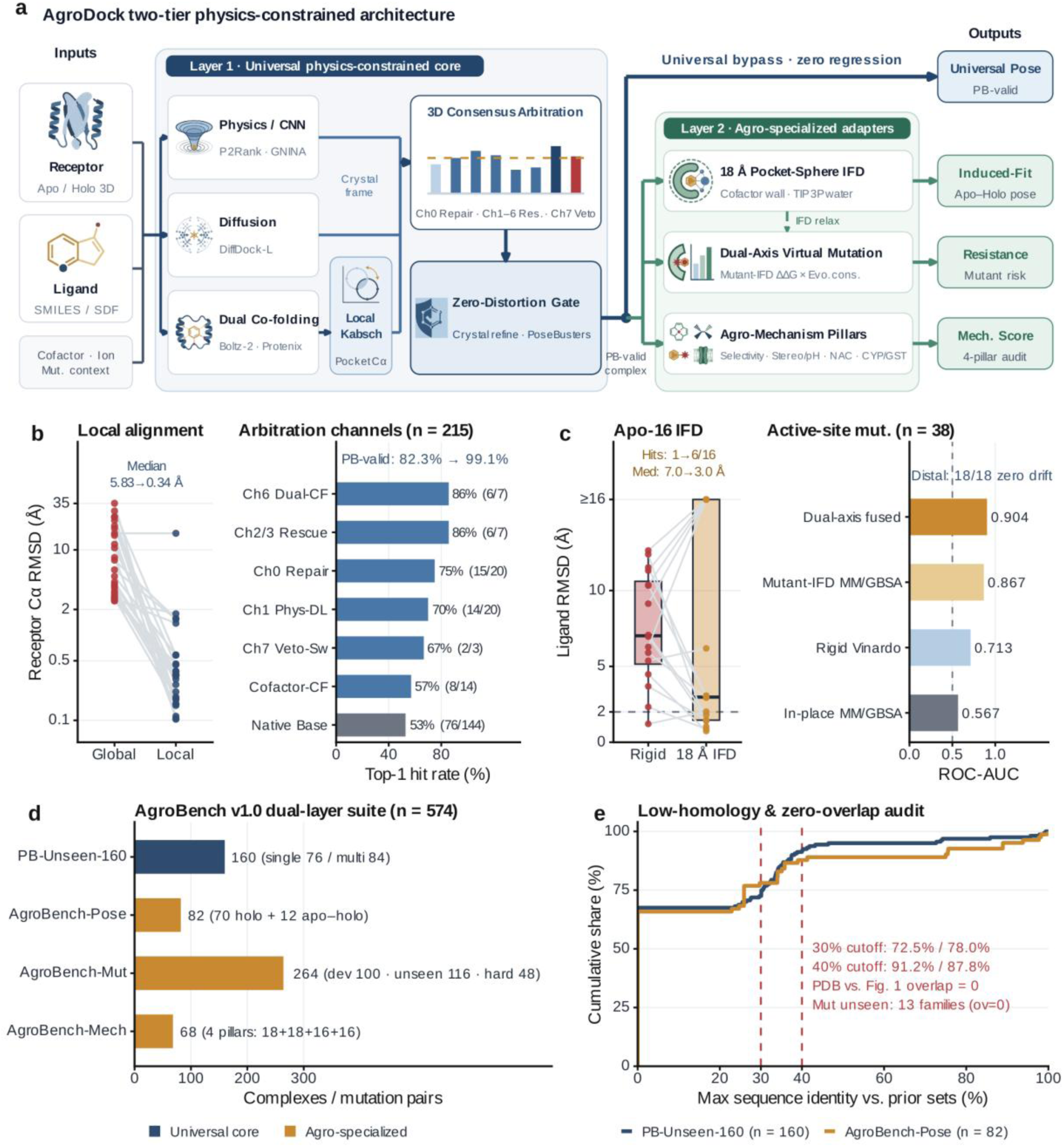
Two-layer AgroDock architecture, diagnostic mechanisms, and zero-leakage AgroBench v1.0 suite. **a**, End-to-end AgroDock workflow. Layer 1 runs parallel P2Rank/GNINA, DiffDock-L, and pocket-aligned Boltz-2/Protenix cofolding into training-free 3D consensus arbitration (Ch0–Ch7) and crystal-safe gating (≤0.75 Å refinement and PoseBusters validation), outputting routine targets via the universal bypass. Layer 2 attaches decoupled modules for 18 Å local-sphere induced fit, dual-axis resistance scoring, and four agricultural mechanism pillars. **b**, Layer 1 validation showing paired Cα alignment errors across 27 multi-domain shifted complexes (left, global versus local Kabsch alignment on log scale) and hit rates per arbitration channel plus PoseBusters validity across 215 prior cases (right). **c**, Layer 2 validation comparing rigid versus 18 Å induced-fit ligand RMSD on Apo-16 (*n* = 16, boxplots as in Fig. 1e, capped >16.0 Å; left) and stepwise ROC-AUC on 38 active-site mutations plus 18 distal negative controls (right, dashed line at 0.50). **d**, Composition of the 574-case two-tier test suite spanning PB-Unseen-160 (*n* = 160) and AgroBench v1.0 (*n* = 414). **e**, MMseqs2 all-against-all maximum sequence identity distributions confirming zero PDB overlap against Fig. 1 sets; vertical lines mark 30% and 40% identity thresholds.

Component benchmarks verified each physical control step (Fig. 2b–c). In Layer 1, restricting Kabsch superposition to binding-pocket Cα atoms eliminated multi-domain cofolding swing, cutting median alignment error across 27 shifted complexes from 5.83 Å to 0.34 Å (Fig. 2b left)^26^. Spatial consensus then selected convergent poses while keeping refinement drift within ≤ 0.75 Å. Across the 215 diagnostic complexes, arbitrated channels reached 66.7%–85.7% hit rates versus 52.8% for unarbitrated baselines, raising PoseBusters validity from 82.3% to 99.1% (Fig. 2b right). In Layer 2, the 18 Å pocket sphere paired cofactor exclusion walls with up to two explicit TIP3P waters during mild annealing. This local relaxation opened collapsed Apo-16 pockets and reduced median ligand RMSD from 7.02 Å to 2.98 Å (6/16 hits; Fig. 2c left)^51^. Combining local mutant relaxation with evolutionary conservation also lifted active-site mutation discrimination across 38 diagnostic cases from 0.567 (static molecular mechanics with generalized Born and surface area solvation [MM/GBSA]) to 0.904 ROC-AUC, while leaving 18/18 distal negative controls unchanged (Fig. 2c right).

### AgroBench v1.0 establishes a zero-leakage multidimensional benchmark for agricultural docking

We assembled a 574-case two-tier blind suite to evaluate out-of-distribution generalization (Fig. 2d–e). For general docking, PB-Unseen-160 (*n* = 160) samples 12 balanced difficulty strata from PoseBusters after excluding all diagnostic and development entries (Supplementary Fig. 2a, Supplementary Table 5)^6^. For agricultural tasks, AgroBench v1.0 (*n* = 414) spans three modules (Fig. 2d, Supplementary Fig. 2b–d). AgroBench-Pose (*n* = 82) covers 70 holo complexes and 12 apo–holo pairs across five target classes, enriched in water bridges (40.2%), cofactor ternaries (39.0%), and metal or heme sites (37.8%; Supplementary Table 1). AgroBench-Mut (*n* = 264) spans 21 targets, separating 8 calibration targets (100 cases) from 13 unseen families (116 cases) and 48 hard negatives (Supplementary Table 2). AgroBench-Mech (*n* = 68) tests species selectivity (18 pairs), protonation and chirality (18 pairs), covalent near-attack geometry (16 cases), and cytochrome P450 (CYP450) or glutathione S-transferase (GST) detoxification (16 cases; Supplementary Table 3). All-against-all MMseqs2 alignment confirmed zero PDB entity overlap with prior sets, with low-homology entries (SeqID < 30%) forming 72.5% of PB-Unseen-160 and 78.0% of AgroBench-Pose (Fig. 2e)^30^.

### Physics-first arbitration raises low-homology accuracy with zero physical violations

On PB-Unseen-160 (*n* = 160), AgroDock achieved 84.4% Top-1 success (135/160, median RMSD 0.91 Å), surpassing Boltz-2 (72.5%, 116/160, two-sided exact McNemar *P* = 0.0013) and four physics or deep-learning baselines (15.0%–54.4%; Fig. 3a, Supplementary Fig. 3a, Supplementary Table 5). AgroDock maintained 100.0% PoseBusters validity with zero empty outputs. In contrast, Boltz-2 dropped to 87.5% validity due to 19 empty runs, and DiffDock-L fell to 30.6% because of steric clashes (Supplementary Fig. 3b). On low-homology proteins (SeqID < 30%, *n* = 116), AgroDock remained highest at 80.2% versus 69.8% for Boltz-2 (*P* = 0.017; Fig. 3a). Stratification by structural difficulty showed identical accuracy on single-chain targets (88.2% versus 88.2%), confirming zero regression on simple receptors. Gains concentrated on multi-chain interfaces (81.0% versus 58.3%), cofactor pockets (81.2% versus 67.5%), and medium-flexibility ligands (89.4% versus 69.7%), improving over Boltz-2 by 13.7–22.7 percentage points (Fig. 3b).

**Fig. 3.**
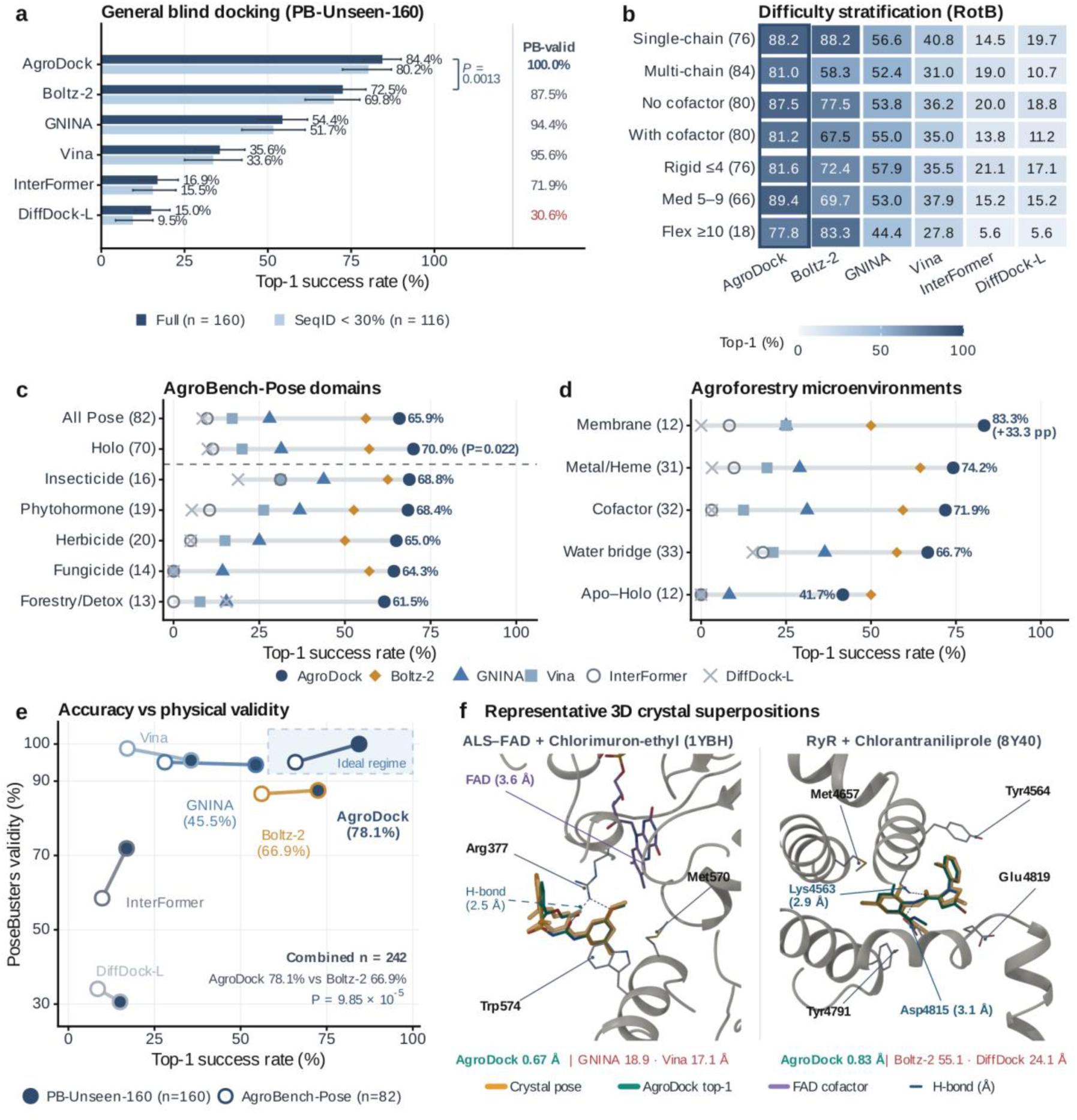
Blind 3D pose prediction across universal unseen and agricultural benchmarks. **a**, Top-1 success rates (RMSD ≤ 2.0 Å plus PoseBusters validity) across six full-coverage methods on PB-Unseen-160 (*n* = 160) and low-homology SeqID < 30% complexes (*n* = 116); error bars denote 10,000-bootstrap 95% confidence intervals (CIs), right bars show validity rates, and *P* values denote two-sided exact McNemar tests. **b**, Difficulty-stratified Top-1 success heatmap across chain counts, cofactor presence, and ligand rotatable bonds on PB-Unseen-160. **c**, Cleveland dot plot of Top-1 success on AgroBench-Pose (*n* = 82), experimental holo complexes (*n* = 70), and five agricultural target domains, with holo-subset McNemar *P* values. **d**, Performance across five challenging agricultural microenvironments in AgroBench-Pose. **e**, Joint accuracy versus PoseBusters validity across merged blind sets (*n* = 242); filled and open circles represent PB-Unseen-160 and AgroBench-Pose, shading marks the high-accuracy/high-validity quadrant, and McNemar significance is shown below. **f**, Atomic overlays of chlorimuron-ethyl in *A. thaliana* ALS–FAD (PDB ID 1YBH, left) and chlorantraniliprole in mutant RyR (PDB ID 8Y40, right), showing crystal poses (translucent amber), AgroDock Top-1 predictions (teal), FAD (lilac), key pocket side chains, hydrogen bonds (dashed), and measured polar distances.

### Bidirectional physical arbitration resolves complex agricultural binding microenvironments

On AgroBench-Pose (*n* = 82), AgroDock reached 65.9% Top-1 success (54/82, median RMSD 1.15 Å), ahead of Boltz-2 (56.1%, *P* = 0.057) and four external baselines (8.5%–28.0%, all *P* < 10⁻⁶; Fig. 3c, Supplementary Table 1). On experimental holo complexes (*n* = 70), AgroDock achieved 70.0% versus 57.1% for Boltz-2 (*P* = 0.022) and ranked first or tied first across all five agricultural domains. Microenvironment breakdown showed gains in transmembrane channels (83.3% versus 50.0% for Boltz-2 and 25.0% for rigid tools), metal/heme centers, cofactor ternaries, and water-bridged pockets (Fig. 3d). On the 12 apo–holo pairs, rigid docking nearly collapsed (0.0%–8.3%). Local pocket annealing recovered 41.7% (5/12 within 0.35–0.77 Å) from unbound coordinates, approaching de novo cofolding with Boltz-2 (50.0%, 6/12) and marking a clear boundary where backbone shifts exceed 2.5 Å (such as 1AW9 at 2.87 Å Cα RMSD; Fig. 3d, Supplementary Fig. 3c). Across all blind complexes (*n* = 242), AgroDock reached 78.1% success versus 66.9% for Boltz-2 (37 versus 10 paired wins, *P* = 9.85 × 10⁻⁵). It rescued 16 of 24 Boltz-2 empty outputs and uniquely occupied the high-accuracy, high-validity quadrant with zero protein clashes (Fig. 3e, Supplementary Fig. 3d).

Two examples show this bidirectional correction (Fig. 3f). In the ternary complex of *Arabidopsis thaliana* acetolactate synthase (ALS), FAD, and chlorimuron-ethyl (PDB ID 1YBH), physics and diffusion baselines drifted 16.86–19.46 Å off-site. Cofolding consensus in AgroDock placed the herbicide at 0.67 Å RMSD, restoring Arg377 hydrogen bonding, Trp574 π-stacking, and the 3.6 Å contact with FAD^53^. Conversely, on chlorantraniliprole bound to the resistant double-mutant ryanodine receptor (RyR, PDB ID 8Y40), prior physical anchoring and ectopic vetoing blocked a 55.08 Å transmembrane misplacement by Boltz-2. The arbitrated pose converged to 0.83 Å and preserved polar contacts with Lys4563 and Asp4815^54^. Neither classical physics nor cofolding wins uniformly across agricultural pockets; arbitration retains the stronger route while blocking catastrophic drift.

### Local-sphere relaxation and evolutionary constraints sustain full-coverage resistance extrapolation

For AgroBench-Mut, three-layer local spheres freed side chains within 5.0 Å, restrained a 16.0 Å buffer shell, and fixed the outer backbone, integrating physics fallback and bounded evolutionary rescue (Fig. 4a). Across 164 unseen blind mutations, AgroDock reached the top ROC-AUC (0.692, PR-AUC 0.777) at 100.0% coverage, exceeding seven physics, deep-scoring, and sequence baselines (ROC-AUC 0.531–0.611, paired *P* = 0.048 to < 0.001; Fig. 4b, Supplementary Table 2)^24,25,49^. Crystal-dependent Vina rescoring dropped from 0.725 on calibration targets to 0.537 on unseen families (*P* < 0.001). AgroDock held 0.679 across 13 unseen families, ahead of Boltz-2 (0.596) and GNINA CNNaffinity (0.637; Supplementary Fig. 4a). Under a uniform 24 GB GPU limit, Boltz-2 ran out of memory on dimeric enzymes exceeding 700 residues (caffeic acid O-methyltransferase [COMT], ALS, and acetyl-CoA carboxylase [ACCase]), missing 25 cases. AgroDock led on the 139 shared cases and scored 0.781 via local physics fallback on those 25 large-dimer mutations (Fig. 4b).

**Fig. 4.**
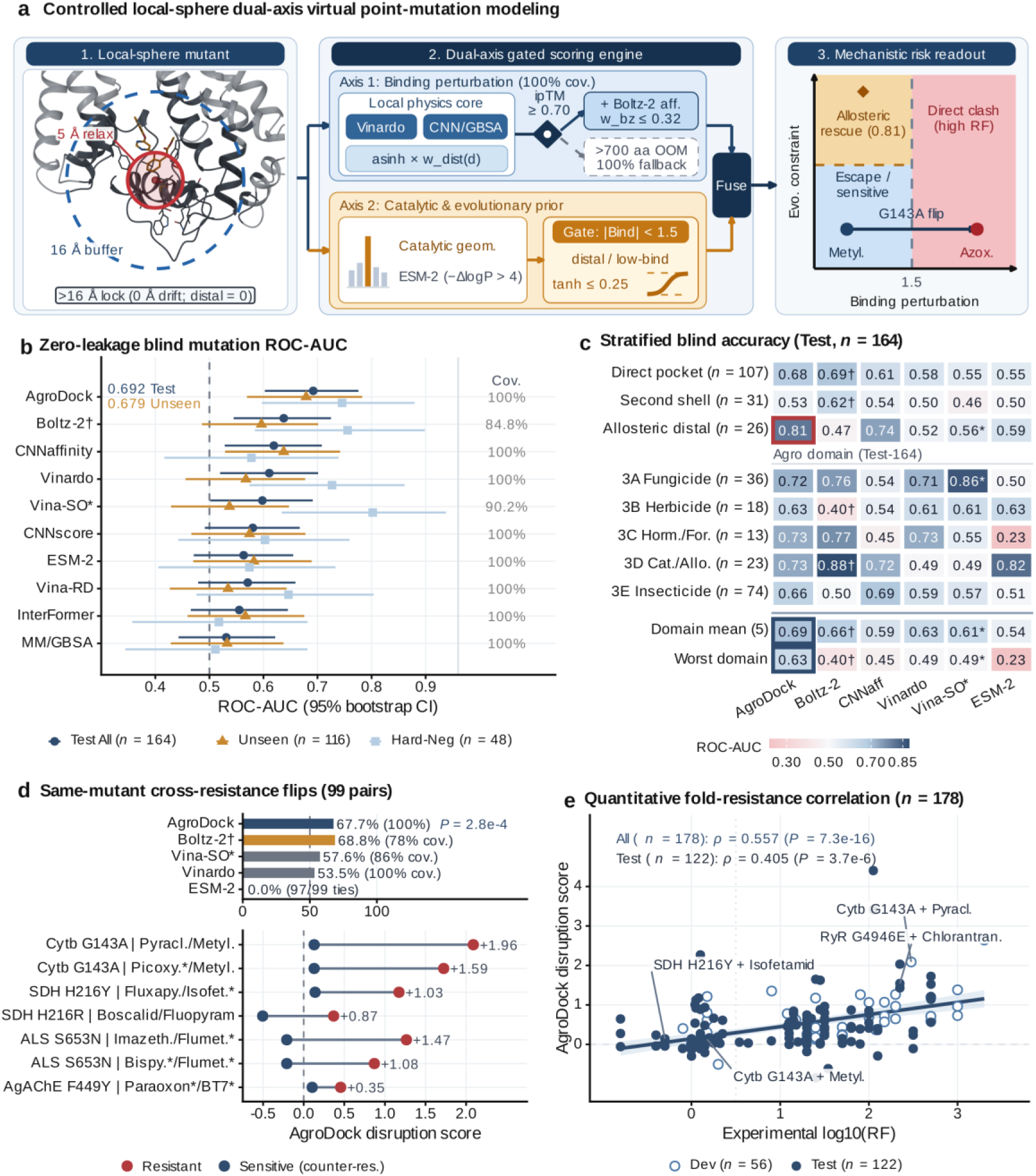
Cross-family resistance extrapolation, cross-resistance inversion, and fold ranking on AgroBench-Mut. **a**, Schematic of three-layer local-sphere mutagenesis and dual-axis scoring: true-scale Cytb G143A spheres (5 Å flexible core, 16 Å buffer, locked exterior; left), gated binding plus bounded catalytic-evolutionary tracks (center), and orthogonal resolution regimes (right). **b**, Forest plot of ROC-AUC with 10,000-bootstrap 95% CIs and sample coverage across ten methods on Test All (*n* = 164), Unseen Targets (*n* = 116), and Seen Hard-Neg (*n* = 48); asterisks mark crystal-dependent scoring and daggers mark Boltz-2 24 GB VRAM overflows. **c**, Heatmap of Test-164 ROC-AUC across spatial mutation depths, five agricultural domains (3A–3E), domain mean, and worst-domain floor; boxes highlight distal allostery and domain summaries (heatmap values are rounded to two decimal places, e.g., 0.625 displayed as 0.63; daggers (†) and asterisks (∗) indicate cells with <90% coverage). **d**, Cross-resistance specificity inversion across 99 literature target–mutation–ligand pairs (top, one-sided binomial *P* against 50% chance) and seven representative dumbbell pairs across fungicides, herbicides, and insecticides (bottom; asterisks denote blind items). **e**, Correlation between AgroDock perturbation score and experimental log10(RF) across 178 quantitative records (filled, blind Test *n* = 122; open, Dev *n* = 56), with linear 95% CI shading and two-sided Spearman *ρ*.

Stratification by spatial depth and target family mapped both strengths and boundaries. On unseen distal allosteric mutations (*n* = 26), pairing the binding axis (0.655) with the catalytic-evolutionary axis (0.552) lifted ROC-AUC to 0.806 (0.904 across all 51 distal cases; Fig. 4c, Supplementary Fig. 4b). Across all five agricultural domains, AgroDock achieved the highest mean ROC-AUC (0.691) and lowest-domain floor (0.625), remaining the only method above 0.50 in every domain. Second-shell indirect mutations (*n* = 31, ROC-AUC 0.525) and pentameric ligand-gated channels (nicotinic acetylcholine receptor [nAChR], 0.484; gamma-aminobutyric acid receptor Rdl subunit [GABA-Rdl], 0.500; versus rigid-pocket RyR, 0.875) mark the limit of static local spheres where long-range gating dominates (Fig. 4c, Supplementary Fig. 4c).

### Dual-axis perturbation resolves cross-resistance inversion and ranks quantitative resistance folds

Across 99 literature pairs sharing the same target and mutation against one resistant and one susceptible ligand, sequence-only ESM-2 produced 97 ties (0.0% resolution) and standalone physics stayed near chance (53.5%–57.6%, *P* > 0.09). AgroDock resolved 67.7% (67/99, *P* = 2.8 × 10⁻⁴; 67.2% across 67 blind pairs, *P* = 0.0034) at 100.0% coverage. It matched Boltz-2 on the 77 shared pairs (68.8%) while recovering 14 of 22 large-dimer pairs dropped by Boltz-2 (Fig. 4d, Supplementary Fig. 4e). Correct inversions included cytochrome b (Cytb) G143A (resistant to strobilurins, sensitive to metyltetraprole), succinate dehydrogenase (SDH) H216Y/R, ALS S653N, and unseen *Anopheles gambiae* acetylcholinesterase (AgAChE) F449Y^33–37^. Atomic overlays showed direct steric gating: Cytb Ala143 Cβ clashed at 2.40 Å against azoxystrobin while leaving 6.89 Å clearance for metyltetraprole, and unseen *Plutella xylostella* RyR G4946E clashed at 2.28 Å against chlorantraniliprole (Supplementary Fig. 4f)^33,34,38^. Across 178 quantitative resistance factor (RF) records (122 blind), AgroDock correlated strongest with log10(RF) (Spearman *ρ* = 0.557, *P* = 7.3 × 10⁻¹⁶; blind *ρ* = 0.405, *P* = 3.7 × 10⁻⁶). Boltz-2 (*ρ* = 0.175, *P* = 0.068), ESM-2, and static MM/GBSA showed no significant correlation (Fig. 4e, Supplementary Fig. 4d). Dual-axis perturbation directly links steric clash geometry to compound selectivity and resistance severity.

### Physicochemical priors resolve selectivity and microstates while defining static chiral limits

Across the 68-case AgroBench-Mech suite, AgroDock reached 86.8% (59/68) overall accuracy and ranked first or tied first in four of five directly comparable tasks (Fig. 5a, Fig. 5f, Supplementary Table 3). On cross-species selectivity (Mech-1, *n* = 18), AgroDock uniquely obtained both top ROC-AUC (0.875) and accuracy (83.3%, 15/18, one-sided binomial *P* = 0.0038). It separated neonicotinoid and butenolide selectivity windows and rejected 5 of 6 negative controls, with only plant–mammalian dual-active nitisinone showing positive bias (Fig. 5b, Supplementary Fig. 5a)^37,39–43^.

**Fig. 5.**
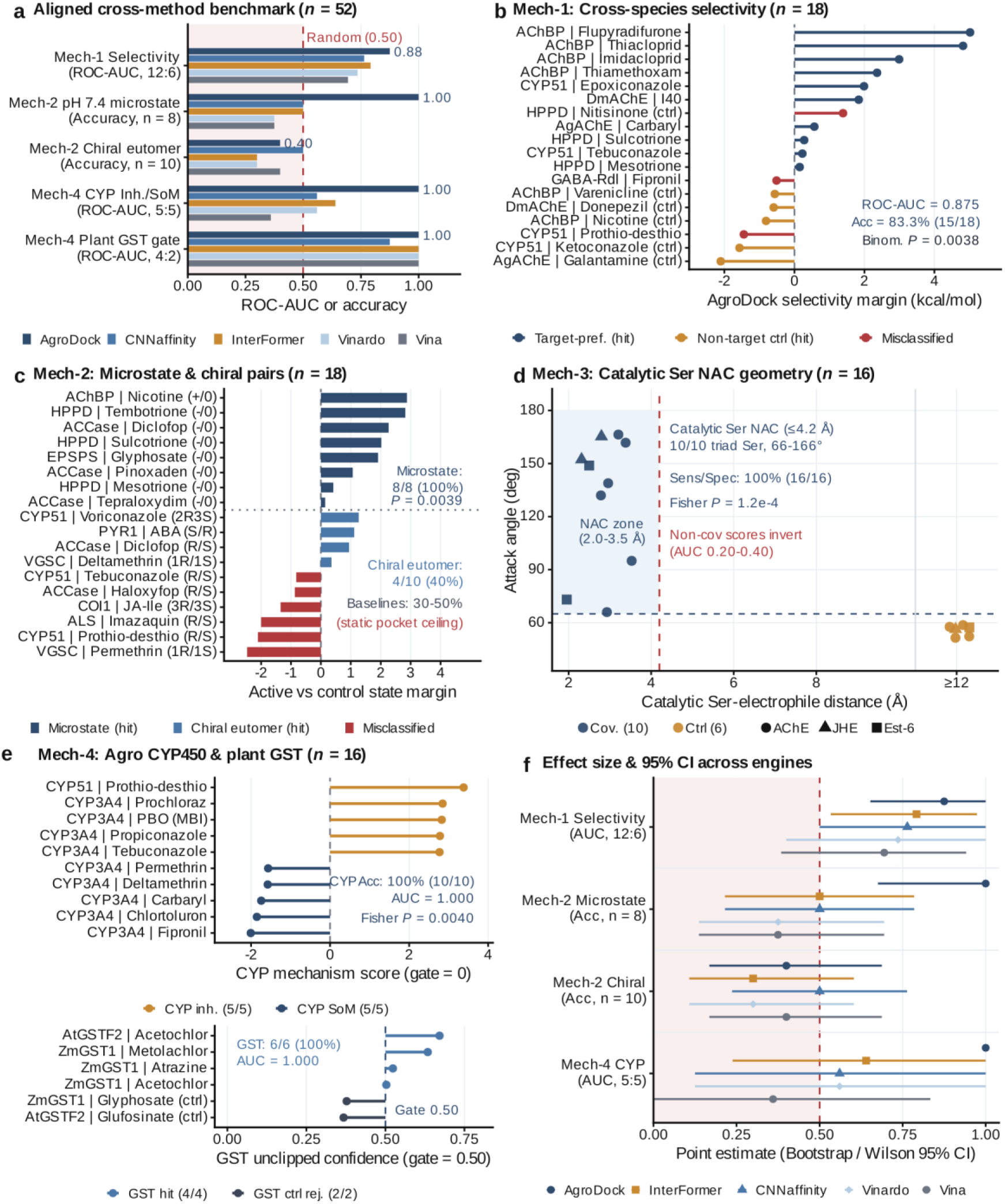
Mechanistic discrimination across species selectivity, protonation, covalency, and metabolism on AgroBench-Mech. **a**, Method comparison across five directly comparable mechanism tasks (*n* = 52 total: selectivity 12∶6, microstates *n* = 8, chirality *n* = 10, CYP 5∶5, and GST 4∶2), reporting ROC-AUC or accuracy with dashed chance lines at 0.50. **b**, AgroDock score deltas across Mech-1 (*n* = 18; target-selective positives versus mammalian or non-selective negatives; one-sided binomial *P*). **c**, AgroDock deltas on Mech-2 (*n* = 18), separating pH 7.4 microstates (*n* = 8, top) from CIP-verified enantiomers (*n* = 10, bottom). **d**, Mech-3 (*n* = 16) catalytic serine near-attack distance–angle space distinguishing covalent organophosphate/carbamate warheads (*n* = 10) from non-covalent controls (*n* = 6, placed ≥12 Å) across AChE, JHE, and Est-6; shading marks 4.2 Å and 65° attack gates (one-sided Fisher exact *P*). **e**, Mech-4 (*n* = 16) separation of CYP450 inhibitors versus soft-spot substrates (top, gate 0, Fisher *P*) and plant GST substrates versus polar non-substrates (bottom, continuous gate 0.50). **f**, Point estimates with 95% CIs (2,000-bootstrap ROC-AUC or Wilson accuracy) across four continuous metrics.

In protonation and chirality tests (Mech-2, *n* = 18), AgroDock reached 100.0% accuracy (8/8, *P* = 0.0039) on pH 7.4 ionized and enolate microstates, whereas four conventional engines stayed near chance (37.5%–50.0%; Fig. 5c, Supplementary Fig. 5b)^39,40^. Inspection of 4-hydroxyphenylpyruvate dioxygenase (HPPD, PDB ID 5YWG) confirmed bidentate 2.25/2.50 Å metal chelation and Phe-sandwich contacts of the tembotrione enolate (Supplementary Fig. 5e left)^40^. On ten Cahn–Ingold–Prelog (CIP)-verified enantiomer pairs, however, AgroDock (40.0%, 4/10) and all competing rigid engines remained within 30.0%–50.0%. Single-frame static scoring cannot resolve subtle chiral free-energy differences (Fig. 5c)^18^.

### Catalytic triad and heme axial focusing resolve covalent inhibition and metabolic detoxification

On serine hydrolase covalent pairs (Mech-3, *n* = 16), conventional non-covalent engines inverted below chance (ROC-AUC 0.200–0.400; Supplementary Fig. 5c)^37,42–45^. Detecting catalytic Ser/Cys triads and narrowing local sampling placed all 10 organophosphate and carbamate warheads within reactive reach of catalytic hydroxyl oxygens (attack distances 1.95–3.53 Å, median 2.86 Å; angles 66.0°–166.4°). All six size-matched non-covalent controls were rejected (100.0% accuracy, one-sided Fisher *P* = 1.2 × 10⁻⁴), including a 3.53 Å near-attack alignment of methomyl at Ser238 in *Drosophila melanogaster* AChE (PDB ID 6XYU; Fig. 5d, Supplementary Fig. 5e center).

In metabolic detoxification tests (Mech-4, *n* = 16), heme distal axial focusing yielded 100.0% CYP450 separation (10/10, ROC-AUC 1.000, *P* = 0.0040 versus 0.360–0.640 for baselines). It distinguished five inhibitors (four heme-iron coordinators plus one mechanism-based inhibitor) from five oxidation substrates, illustrated by propiconazole 3.22 Å iron coordination versus permethrin 3.14 Å soft-spot positioning in CYP3A4 (PDB ID 1TQN; Fig. 5e top, Supplementary Fig. 5e right)^46,47^. On weakly binding plant GSTs (ZmGST1 and AtGSTF2), continuous confidence scoring gave 100.0% separation (6/6, *P* = 0.0667) at the 0.50 gate between four herbicide substrates and two polar controls (glyphosate and glufosinate; Fig. 5e bottom, Supplementary Fig. 5d right)^48^. Encoding reaction-trajectory and coordination geometry directly as physical priors outperforms unconstrained non-covalent scoring on scarce mechanistic datasets.

### On-demand routing and traceable tiered workflows cut heavy compute while lowering bench barriers

To balance accuracy and compute budgets, we packaged AgroDock into CPU-only Fast (0 GB VRAM), single-GPU Standard (12 GB, default), and workstation Pro (≥20 GB) tiers from one frozen codebase (Fig. 6a, Supplementary Table 4). Across the 242 pose benchmarks, Fast finished in a median 13.9 s with 56.2% Top-1 success and 99.2% validity, ahead of Vina (29.3%) and GNINA (45.5%). Standard took 145.6 s for 74.4% combined success (99.6% validity), matching Pro at 65.9% on AgroBench-Pose. Pro finished in 359.1 s, reaching 84.4% on PB-Unseen-160 (versus 78.8% for Standard, *P* = 0.0225), 78.1% overall, and full 86.8% mechanism accuracy (Fig. 6b, Fig. 6e). On unseen resistance mutations (*n* = 164), Fast required 3.8 s (ROC-AUC 0.622), Standard led all tiers in 8.4 s (ROC-AUC 0.706, unseen 0.691), and Pro took 11.6 s (0.692) with relaxed 3D structures (Fig. 6c).

**Fig. 6.**
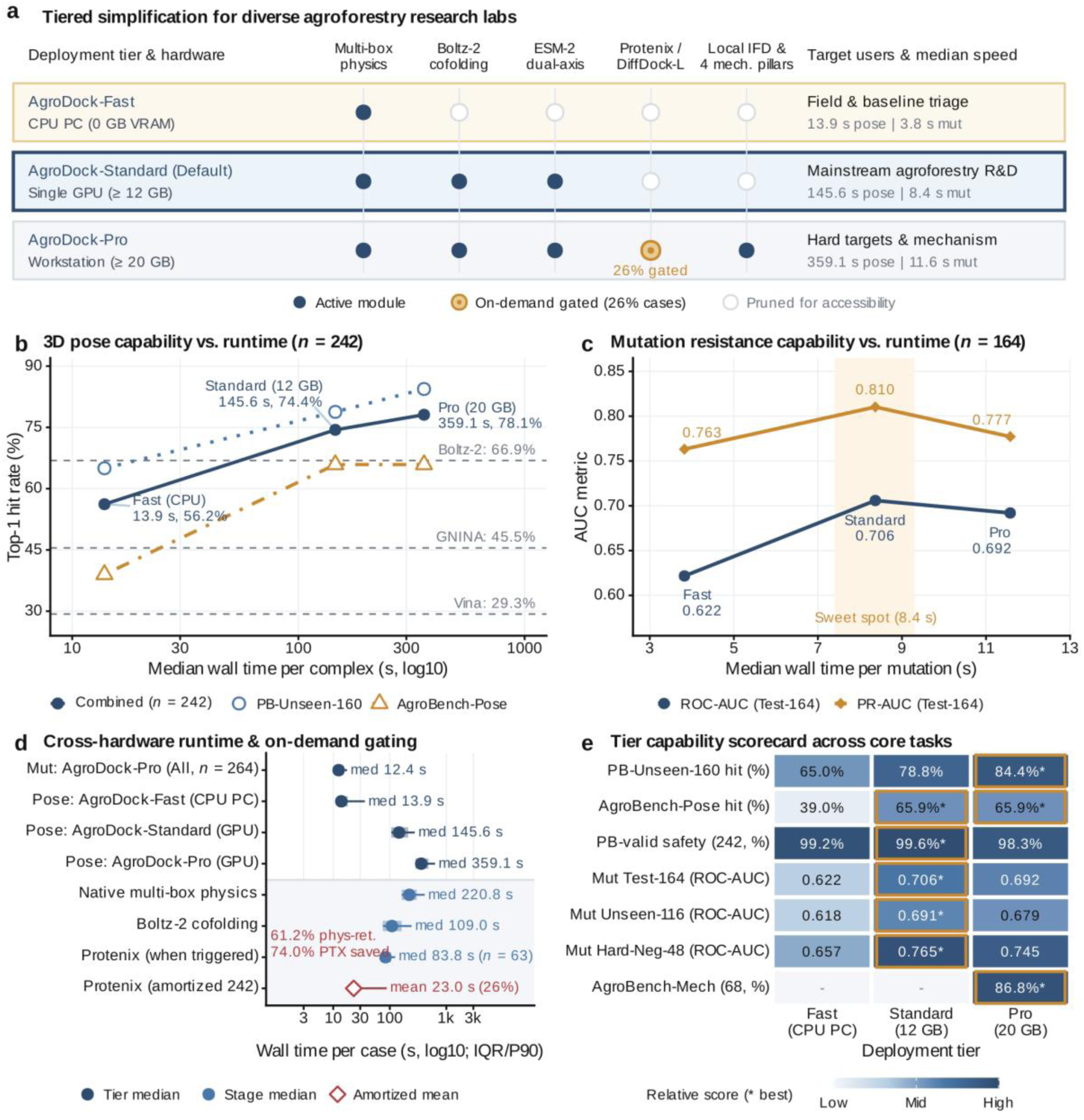
Modular deployment tiers, Pareto trade-offs, and cross-hardware throughput. **a**, Module matrix, target workflows, hardware requirements, and median throughput across AgroDock-Fast (CPU, 0 GB VRAM), AgroDock-Standard (single GPU ≥12 GB, default), and AgroDock-Pro (workstation ≥20 GB); filled, ringed, and open circles denote active, gated, and pruned modules. **b**, Log-runtime versus Top-1 pose success Pareto curves on merged blind complexes (*n* = 242), PB-Unseen-160 (*n* = 160), and AgroBench-Pose (*n* = 82) relative to standalone baselines (dashed lines). **c**, Single-mutation runtime versus ROC-AUC and PR-AUC trade-offs across tiers on Test-164 (*n* = 164), highlighting AgroDock-Standard. **d**, Cross-hardware runtime distributions (median, IQR bar, P90 whisker) for end-to-end tiers and Pro sub-modules, with the diamond showing amortized Protenix cost across 242 targets (Mut: AgroDock-Pro reports median 12.4 s across all *n* = 264 AgroBench-Mut mutations versus 11.6 s on the *n* = 164 blind test subset in **a** and **c**). **e**, Normalized capability matrix across seven core benchmarks, with asterisks and amber borders indicating row-best performance.

Ablation and routing logs validate these tier assignments (Fig. 6d, Supplementary Fig. 6a–d, Supplementary Table 4). Six-stage pose ablations showed that ungated cofolding cascades dropped validity to 89.0%–90.0%, whereas gated Pro improved valid success (*P* = 2.5 × 10⁻⁴). Leave-one-out mutation ablations identified ipTM-gated Boltz-2 affinity and GNINA 3D-CNN as main drivers over static MM/GBSA (0.531, *P* < 0.001). Removing OpenMM MM/GBSA yielded the higher-scoring Standard tier (0.706). After dual-engine checks with Boltz-2, explicit routing retained physics-derived native or pocket-sphere-refined (Rule-D) poses without generative replacement in 61.2% (148/242) of complexes and rescued 80.9% of the remaining 38.8% discordant cases. Secondary Protenix execution dropped to 26.0% (63/242) of targets (23.0 s amortized cost, skipping 74.0% of Protenix cofolding; Supplementary Table 5). Finally, the browser workbench automates structure repair, protonation, cofactor retention, and microstate generation while logging seeds and routing channels into exportable reports. Experimental biologists can inspect 3D contacts, PoseBusters audit cards, and seven agricultural case studies directly without command-line scripting.

## Discussion

All-atom cofolding has improved accuracy on standard docking benchmarks, yet independent tests show that single models still struggle to unite low-homology generalization, physical validity, and mutation sensitivity^6–10^. Our error analysis traces this trade-off to distinct, non-overlapping failure modes rather than insufficient network capacity. Neural confidence scores capture internal geometric consistency and sequence familiarity instead of steric repulsion, so unarbitrated cascades allow high-confidence cofolding errors to overwrite valid physical poses^11–13^. Placing training-free stereochemical checks upfront as a filter ensures agreement only when independent routes converge in 3D space. Routing logs confirm that over 60% of routine complexes retain verified physical poses, reserving secondary Protenix cofolding for the 26.0% discordant cases.

These mechanisms matter acutely in crop protection and plant research, where experimental structures are sparse and agrochemicals differ from human oral drugs^14,15,17^. Confining mutant relaxation to local pocket spheres and adding evolutionary conservation resolves both sequence-model blindness to ligand chemistry and memory overflow on large dimeric enzymes. Notably, dropping single-frame implicit-solvent MM/GBSA improved unseen mutation ranking, likely because continuum solvation noise at one static frame masks small point-mutation energy shifts. For specialized assays, encoding metal chelation, physiological microstates, catalytic proximity, and heme geometry directly proved far more reliable than unconstrained scoring. Together with the homology-isolated AgroBench v1.0 benchmark, AgroDock equips agricultural researchers with quantitative structural tools for target selectivity, resistance profiling, and active-molecule screening.

Software usability also governs whether structural modeling reaches wet-lab workflows. Multi-GPU requirements and raw coordinate outputs limit routine adoption outside computational groups. By packaging Fast CPU triage and GPU consensus tiers behind automated preparation and interactive 3D contact reports, AgroDock lets plant biologists test binding hypotheses and prioritize site-directed mutagenesis without command-line expertise.

Blind benchmarking also marks clear boundaries for fast static approximations. All five rigid engines performed near chance on chiral enantiomers, because subtle mirror-image energy differences depend on induced fit and discrete water entropy^18^. Likewise, local pocket spheres cannot model global apo backbone shifts above 2.5 Å, pentameric channel gating, or second-shell allosteric relays, and target affinity alone cannot predict cross-species absorption or metabolism. Sparse experimental structures also limit sample counts for several specialized mechanisms. In practice, these limits argue for a tiered pipeline: AgroDock performs high-throughput triage and clash-free complex assembly, passing prioritized candidates to explicit-solvent molecular dynamics or crystal-free free-energy perturbation^56^.

As cryo-EM structures of agricultural ion channels and fragment-based agrochemical libraries grow, AgroBench v1.0 can expand alongside new experimental entries^54,55^. Uniting physical filtering with local target modeling and accessible tiered execution provides a practical path from raw protein sequences to testable resistance and crop-protection hypotheses.

## Methods

### Public diagnostic cohorts and AgroBench v1.0 curation

General docking diagnostics used PoseBusters PB-120 (*n* = 120) and PLINDER-95 (*n* = 95, yielding 78 non-overlapping cases in PLINDER-78 and 215 combined cases)^6,19^. Five external baselines—AutoDock Vina v1.2.5, GNINA v1.3.2, DiffDock-L, InterFormer v0.2, and MSA-enabled Boltz-2 v2.2.1—ran on stripped proteins using P2Rank v2.5.1 pocket predictions where applicable^1–3,5,20,21^. Top-1 success required symmetry-corrected heavy-atom RMSD ≤ 2.0 Å and passing all PoseBusters stereochemical and steric checks. Miscalibration tracked ipTM ≥ 0.70 among Boltz-2 failures and scores below −7.0 kcal/mol for Vina-only rescoring; Apo-16 pairs underwent backbone Cα superposition before rigid GNINA docking. Taxonomic structure coverage queried 126,437 protein–organic ligand (150–900 Da) complexes via RCSB PDB Search API v2^22^. Chemical space profiling compared PubChem FDA single-ingredient drugs (*n* = 1,686) against EU/USDA commercial pesticides (*n* = 990) after RDKit desalting, mass filtering, and InChIKey deduplication^23^. Mut-100 evaluated nine external baselines including OpenMM in situ MM/GBSA, ESM-2 650M log-likelihood differences, and Vinardo empirical scoring^24,25,49^.

The 574-case non-overlapping test suite comprises PB-Unseen-160 (*n* = 160), drawn from PoseBusters across 12 strata after removing diagnostic and calibration entries, and AgroBench v1.0 (*n* = 414)^6^. AgroBench v1.0 spans three modules: AgroBench-Pose (*n* = 82; 70 holo and 12 apo–holo pairs across five agricultural domains), AgroBench-Mut (*n* = 264; 8 calibration targets, 13 unseen families, 48 hard negatives, 99 cross-resistance pairs, and 178 fold-resistance records), and AgroBench-Mech (*n* = 68; species selectivity, pH 7.4 microstates, RDKit CIP-verified chirality, covalent warheads, and CYP450/GST metabolism)^18,22,33–48^. Resistance and mechanistic labels were compiled from peer-reviewed toxicology and structural literature without wet-lab experimentation. Before blind testing, all-against-all MMseqs2 alignment verified sequence isolation (30% and 40% thresholds) and zero PDB entity overlap against prior diagnostic sets^30^.

### Two-layer AgroDock architecture and specialized physical modeling

Layer 1 runs P2Rank/GNINA multi-box sampling (Vinardo plus 3D-CNN), DiffDock-L, and dual cofolding with Boltz-2 and on-demand Protenix (greedily cropping complexes above 750 residues within an 18.0 Å interface radius)^21,27,49^. Cofolding poses undergo local pocket Cα Kabsch alignment onto the input frame before training-free 3D spatial consensus selection across eight mutually exclusive arbitration channels (Ch0–Ch7)^26^. Priority rules perform intra-cavity rescue, cross-route agreement, gold consensus, and ectopic vetoing, followed by ≤ 0.75 Å crystal-safe refinement and PoseBusters gating (AgroTrustGate). Channel behavior was profiled on the 215-case diagnostic cohort and 27 realigned pairs^6,19^.

Layer 2 attaches three modular adapters downstream of validated poses. The first builds an 18.0 Å pocket-sphere induced-fit engine in OpenMM 8 (Amber14 ff14SB, OpenFF 2.0.0 Sage, GBn2 implicit solvent), verified on Apo-16 pairs^24,28,29,50,51^. It inserts missing chain-break TER records, applies cofactor exclusion walls with up to two explicit TIP3P bridging waters across 3.85–5.60 Å polar gaps, runs 12 ps annealing at 310 K over 7.5 Å flexible residues, and writes relaxed coordinates back. The second adapter builds three-layer mutant spheres (5.0 Å free relaxation, 5.0–16.0 Å harmonic restraint, >16.0 Å fixed backbone, and exact zero short-circuiting beyond 15.0 Å) using fixed wild-type ligand coordinates for throughput^24,29,50^. The binding axis applies 4 asinh(*x*/4) damping to weighted GNINA Vinardo (1.0), CNNaffinity (1.2), CNNscore (0.8), and in situ MM/GBSA (0.8) deltas multiplied by distance decay *w*_dist_(*d*) = [1 + exp ((*d* − 12.0)/2.0)]^−1^ (1.0 for *d* ≤ 8.0 Å). Boltz-2 affinity merges via *w*_bz_ = 0.32 · min (1, (ipTM − 0.70)/0.20) when ipTM ≥ 0.70, falling back to the local physics axis on memory overflow or low confidence. The evolutionary axis flags Protein–Ligand Interaction Profiler (PLIP) 6.5 Å catalytic polar shifts and applies bounded ESM-2 650M regularization 0.25 tanh ((−Δlog *P* − 4.0)/3.0) only when |Bind| < 1.5 and −Δlog *P* > 4.0, with axis behavior verified on 38 active-site and 18 distal development mutations^25,32^. The third adapter models four mechanisms. Mech-1 and Mech-2 pair GNINA 1.3 sampling (20 Å box) with PLIP filtering and dielectric-aware OpenMM 8 MM/GBSA (ε = 4.0 transmembrane, ε = 78.5 soluble)^2,24,29,32^. Mech-3 identifies catalytic Ser/Cys triads (≤ 4.2 Å to His NE2/ND1) for 12 Å pre-reaction focusing, gating warheads by near-attack distance (d ≤ 4.2 Å) and angle (≥ 120° inline or 55°–145° out-of-plane for organophosphates; 65°–145° for carbamates). Mech-4 targets heme distal axes (**r**_Fe_ + 3.2 Å · **n̂**) within 14 Å boxes across a 2.5 kcal/mol Vinardo window to separate Type-II coordinators, mechanism-based inhibitors, and metabolic soft spots (2.8–5.8 Å), while scoring plant GST substrates continuously around a 0.50 gate.

### Blind evaluation protocols, modular tiers, and timing telemetry

The 242-case pose benchmark compared six full-coverage methods, while on-demand Protenix was tested separately in tier and ablation runs^1–3,5,20,27^. Apo–holo evaluations used unbound apo receptors mapped onto holo coordinates by pocket-backbone superposition^26^. Resistance benchmarking evaluated nine external baselines (using three diffusion samples for Boltz-2 within 24 GB VRAM limits), and mechanism baselines (Vina, GNINA, and InterFormer v0.2) ran within 20 Å pocket boxes under seed 42^1,2,5,20,24,25,49^. Three tiers run from one frozen codebase without subset-specific tuning. AgroDock-Fast (0 GB VRAM) keeps multi-box physical sampling, constrained MMFF94s refinement, AgroTrustGate, and CPU-only pocket redocking deltas for resistance scoring^52^. AgroDock-Standard (12 GB GPU) adds Boltz-2 consensus and dual-axis scoring while disabling Protenix, DiffDock-L, and OpenMM modules. AgroDock-Pro (≥20 GB GPU) enables full arbitration, 18.0 Å induced fit, MM/GBSA, and all four mechanism modules. Pose ablations ran on all 242 complexes and resistance leave-one-out ablations ran on Test-164. Wall-clock timings were recorded serially via monotonic clocks on a GPU-disabled 32-core host (CPU subsets, *n* = 20 each) and on a single RTX 3090 (24 GB) across all GPU tiers. Both invoked and dataset-amortized Protenix runtimes (counting uninvoked cases as 0 s) were logged alongside explicit arbitration channels.

### Automated preparation and interactive workbench

To lower setup barriers and preserve provenance, the web workbench automates missing-atom/chain repair, site-specific pH protonation, cofactor/metal retention, and ligand microstate/conformer enumeration. Run configurations, scheduled engines, explicit routing channels, pocket boxes, preparation manifests, and default seed 42 are recorded for exportable PDF/HTML reports, alongside PoseBusters audit tabs, trust grading cards, and seven agricultural demo cases.

### Statistical analysis

All statistical analyses were scripted in Python v3.11.15 using NumPy v1.26.4, SciPy v1.17.1, and scikit-learn v1.8.0, with fixed random seed 2026 for bootstrap resampling and seed 42 for docking baselines^31^. Sample sizes *n* denoted independent complexes, point mutations, or literature compound pairs without arbitrary data exclusion. Pose benchmarks treated empty outputs as failures in the full-cohort denominator, whereas memory-constrained baseline omissions on large targets were reported via coverage rates alongside paired-intersection tests. In two cases where AgroDock generated valid PoseBusters-passing 3D poses whose ligand topology could not be graph-matched to the crystal reference for symmetry-corrected RMSD computation (8d5d_5DK in PB-Unseen-160 and 2ZSH in AgroBench-Pose), RMSD was left undefined and both were conservatively scored as failures (agrodock_hit = False). True empty-output rates for AgroDock were 0.0% (0/160) on PB-Unseen-160 and 2.4% (2/82; 1ZOY and 5BSW) on AgroBench-Pose (Supplementary Tables 1 and 5). Continuous chemical descriptors and energy distributions used two-sided Mann–Whitney U tests, and categorical proportions used two-sided Fisher exact tests. Ninety-five percent confidence intervals used 10,000 non-parametric percentile bootstrap resamples for pose success and resistance ROC-AUC/PR-AUC, 2,000 bootstrap resamples for mechanism ROC-AUC, and Wilson intervals for binary accuracy. Paired pose success used two-sided exact McNemar tests, and paired resistance ROC-AUC differences used 4,000 paired bootstrap resamples. Directional hypotheses for cross-resistance reversal, selectivity, microstates, and chirality used one-sided exact binomial tests against 50% (paired with one-sided Wilcoxon signed-rank tests where continuous). Covalent and metabolic contingency tables used one-sided Fisher exact tests, and quantitative fold-resistance correlations used two-sided Spearman *ρ* and Pearson *r*. Significance was evaluated at *α* = 0.05 using exact unadjusted *P* values for primary hypotheses, with multi-baseline comparisons interpreted alongside effect sizes and confidence intervals.

### Software versions and open-source compliance

Third-party tools and model weights used fixed releases: AutoDock Vina v1.2.5 (Apache-2.0), GNINA v1.3.2 (Apache-2.0), DiffDock-L (MIT), InterFormer v0.2 (Apache-2.0), Boltz-2 v2.2.1 (MIT), Protenix v2.0.0 (Apache-2.0), P2Rank v2.5.1 (MIT), OpenMM v8.4.0 (MIT and LGPL), OpenFF Toolkit v0.18.0 (MIT), PDBFixer v1.12.0 (MIT), RDKit v2023.9.6 (BSD-3-Clause), PoseBusters v0.3.1 (BSD; used for frozen benchmark evaluations, with the release container and standalone validation environment supporting compatible v0.6.5), PLIP v3.0.0 (GPL-2.0-only), PROPKA v3.5.1 (LGPL-2.1), Dimorphite-DL v2.0.2 (Apache-2.0), Meeko v0.7.1 (LGPL-2.1), Open Babel v3.1.1 (GPL-2.0), ESM-2 650M (fair-esm v2.0.0, MIT), and MMseqs2 v13.45111 (GPL-3.0)^1–3,5,6,20,21,24,25,27,28,30,32^. External engines and command-line tools run in isolated environments or subprocess boundaries, and pretrained model weights are used unmodified under upstream licenses without redistribution. The public release includes third-party license notices and process-isolation compliance alongside AgroDock source code, AgroBench v1.0 index files, and evaluation scripts.

## Data availability

All benchmark manifests, curated case metadata, AgroBench v1.0 evaluation tables, statistical summaries, and source data underlying Figs. 1–6 and Supplementary Figs. 1–6 are publicly available without restrictions in Supplementary Tables 1–5 and in the frozen benchmark archive (AgroBench_v1.0_frozen_archive.tar.gz) deposited on Figshare under accession DOI 10.6084/m9.figshare.35155708 (https://doi.org/10.6084/m9.figshare.35155708). Experimental protein–ligand structures analyzed in this study are publicly available in the RCSB Protein Data Bank (https://www.rcsb.org) under the accession codes listed in Supplementary Tables 1 and 5 and indexed alongside diagnostic cohorts and structural templates for AgroBench-Mut and AgroBench-Mech in the Figshare archive; peer-reviewed literature sources (PMIDs and DOIs) for all resistance and mechanistic labels are provided in Supplementary Tables 2 and 3. Drug and pesticide chemical space comparisons were derived from public PubChem (https://pubchem.ncbi.nlm.nih.gov), the EU Pesticides Database (https://ec.europa.eu/food/plant/pesticides/eu-pesticides-database), and USDA/US EPA pesticide registration records, with the deduplicated 150–900 Da compound tables archived in Source Data and the Figshare deposit. Source data are provided with this paper.

## Code availability

The AgroDock platform source code, Docker and Pixi deployment specifications (CPU-only Fast and GPU Standard/Pro tiers), interactive web workbench, benchmark evaluation pipelines, and figure-reproduction scripts are publicly available without restrictions under the MIT License at GitHub (https://github.com/renxingyuwell/AgroDock; release v1.0.0, https://github.com/renxingyuwell/AgroDock/releases/tag/v1.0.0), with prebuilt container images published on GitHub Container Registry (ghcr.io/renxingyuwell/agrodock:fast, :standard, and :pro). External docking, cofolding, and cheminformatics engines are invoked via isolated environments or subprocess boundaries and depend on their respective upstream releases and unmodified pretrained weights without redistribution; exact versions and upstream license terms are detailed in the Methods section (“Software versions and open-source compliance”) and in the repository license notices (THIRD_PARTY_LICENSES.md).

## Acknowledgements

This work was supported by the Talent Research Fund of Northwest A&F University.

## Author contributions

X.R. conceived the study, led the overall project design, developed the AgroDock architecture, core physical arbitration algorithms, and web/CLI platform, performed benchmark evaluations and statistical analyses, prepared the figures, and wrote the original manuscript. Y.L., W.X., J. Fu, and K.W. collected and curated the AgroBench v1.0 structural, resistance-mutation, and mechanistic datasets, verified primary literature annotations, and conducted end-to-end workflow validation. H.Y., H.W., and B.Z. provided methodological optimization, domain-specific biological guidance, and critical feedback on the analytical framework. Y.W., Z.M., and J. Feng supervised the study, coordinated resources and funding acquisition, and critically revised the manuscript. All authors discussed the results, reviewed and edited the manuscript, and approved the final version.

