## Supplementary_Information for "AgroDock: a cross-model docking platform uniting universal physical arbitration with agricultural target interaction prediction"

**Running title:** AgroDock: Physics-governed agricultural docking


**Authors:** Xingyu Ren[1,2,*], Yingchen Liu[1,2], Wenyuan Xu[1,2], Jinlei Fu[1,2], Kaiyuan Wei[1,2], He Yan[1,2], Hua Wu[1,2], Bin Zhang[1,2], Yong Wang[1,2,*], Zhiqing Ma[1,2,*], Juntao Feng[1,2,*]

**Affiliations:** [1] College of Plant Protection, Northwest A&F University, Yangling, Shaanxi 712100, China; [2] Engineering and Research Center of Biological Pesticide of Shaanxi Province, Northwest A&F University, Yangling, Shaanxi 712100, China

***Corresponding author(s):** Xingyu Ren (renxingyumail@163.com), Juntao Feng (fengjt@nwafu.edu.cn), Zhiqing Ma (zhiqingma@nwafu.edu.cn), and Yong Wang (wy2010102163@163.com).


#### Contents



| Section / Item | Description |
| --- | --- |
| **Supplementary Note 1** | Statistical accounting for graph-match RMSD edge cases, software versions, and interactive workbench demos |
| **Supplementary Fig. 1** | Supplementary diagnostics of confidence miscalibration, structural gaps, and mutation baselines |
| **Supplementary Fig. 2** | Detailed stratification of the 574-case zero-leakage evaluation suite |
| **Supplementary Fig. 3** | Supplementary accuracy curves, validity violations, and pairwise pose scatter |
| **Supplementary Fig. 4** | Cross-cohort resistance generalization, dual-axis decomposition, and 3D clash views |
| **Supplementary Fig. 5** | Case-level mechanism heatmaps, non-covalent inversion, detoxification windows, and 3D views |
| **Supplementary Fig. 6** | Controlled ablations, explicit routing channels, and per-case runtime distributions |
| **Supplementary Table 1** | AgroBench-Pose 82 complexes, microenvironments, and per-case predictions (Excel) |
| **Supplementary Table 2** | AgroBench-Mut 264 mutation pairs, DOIs, and dual-axis scores (Excel) |
| **Supplementary Table 3** | AgroBench-Mech 68 mechanism cases across four agricultural pillars (Excel) |
| **Supplementary Table 4** | AgroDock modular deployment tiers and controlled ablation summaries (Excel) |

| | |
|---|---|
| **Supplementary Table 5** | PB-Unseen-160 160 complexes and Ch0–Ch7 explicit arbitration audit (Excel) |
| **Source Data** | Panel-indexed Source Data workbook for Figs. 1–6 and Supplementary Figs. 1–6 (Excel) |

### Supplementary Note 1: Benchmark Accounting, Software Releases, and Reproducibility

**1. Conservative accounting of topology graph-match edge cases.** Across all 242 blind docking evaluations (PB-Unseen-160, $n = 160$; AgroBench-Pose, $n = 82$), empty outputs were strictly scored as misses within the full-cohort denominator. Specifically, two complexes—**8d5d_5DK** in PB-Unseen-160 and **horm_2zsh_gid1_ga3 (2ZSH)** in AgroBench-Pose—yielded valid 3D ligand conformations passing every PoseBusters physical check (*agrodock_pb* = True), but ligand topological graph matching against the experimental reference coordinates could not resolve a symmetry-corrected RMSD (*agrodock_rmsd* = None). Both complexes were conservatively counted as failures (*agrodock_hit* = False). Excluding those two graph-match edge cases, AgroDock produced zero empty poses on PB-Unseen-160 (0/160, 0.0%) and only two true empty outputs on AgroBench-Pose (1ZOY and 5BSW; 2/82, 2.4%). See Supplementary Tables 1 and 5 (*Methodological_Notes* tabs).

**2. PoseBusters versioning across benchmark freeze and container deployment.** All frozen benchmark tables and figures reported in this study were evaluated with **PoseBusters v0.3.1** under the *agrodock-unified-final-batch-2026-11-25* evaluation freeze. To ensure long-term installation stability across Python environments and Docker deployments, the open-source AgroDock repository and container images support compatible **PoseBusters v0.6.5** using the same stereochemical and steric validity ruleset.

**3. Interactive browser workbench demo suite.** The public AgroDock web workbench ships with **seven agricultural demonstration cases** covering general multi-chain cofolding consensus (*A. thaliana* ALS–FAD 1YBH), HPPD metal-chelation tautomerism (5YWG), cross-species neonicotinoid selectivity, pH 7.4 enolate microstates, covalent serine-hydrolase attack (DmAChE 6XYU), CYP450 heme-iron axial coordination vs. oxidation, and Cytb G143A resistance mutagenesis.

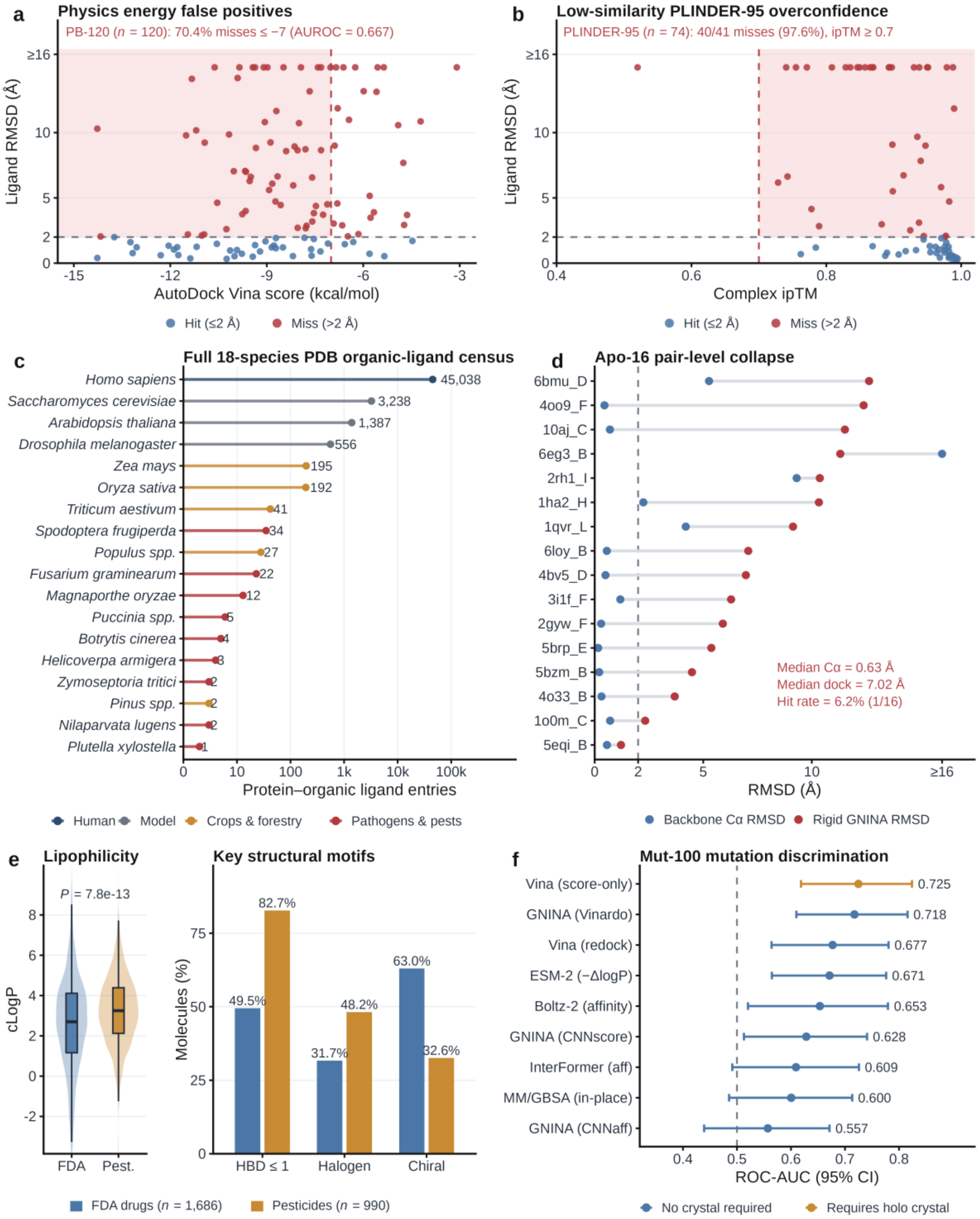



**Supplementary Fig. 1 | Supplementary diagnostics of confidence miscalibration, structural gaps, and mutation baselines.**

**a**, AutoDock Vina binding energy versus ligand RMSD on PB-120 ($n = 120$); dashed lines mark 2.0 Å and −7.0 kcal/mol, capping outliers >16.0 Å. **b**, Boltz-2 ipTM versus ligand RMSD on valid PLINDER-95 outputs ($n = 74$). **c**, Complete RCSB PDB log-counts across 18 taxonomic groups using Fig. 1d criteria. **d**, Paired receptor Cα RMSD and rigid GNINA ligand RMSD dumbbell plot on Apo-16 ($n = 16$). **e**, Distribution of cLogP (left; boxplots and two-sided Mann–Whitney U test as in Fig. 1e) and proportions of HBD ≤ 1, halogens, and chiral centers (right) for FDA drugs ($n = 1,686$) versus pesticides ($n = 990$). **f**, Forest plot of ROC-AUC with bootstrap 95% CIs across nine external baselines on Mut-100 ($n = 100$; Boltz-2 $n = 69$).

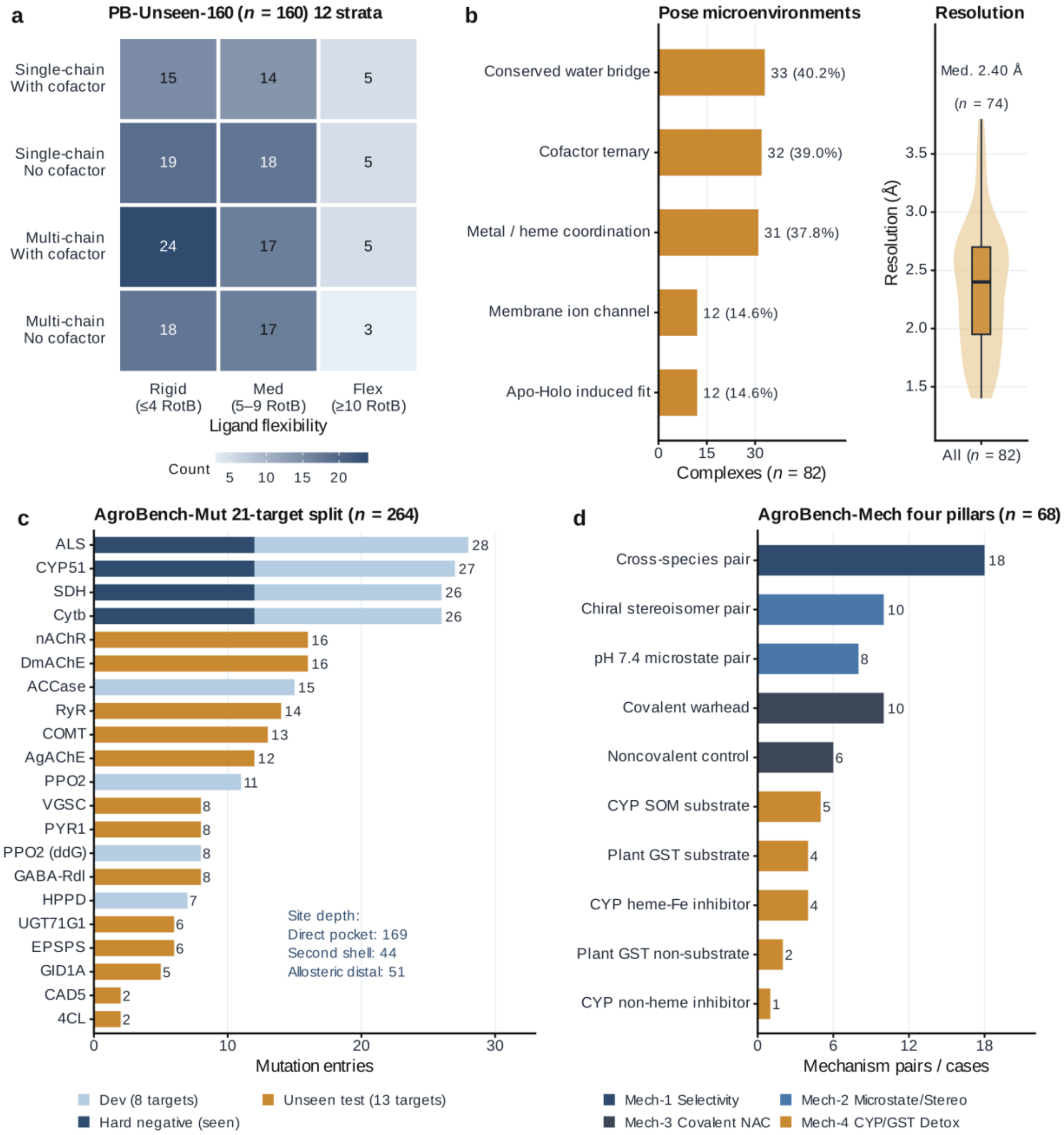


**Supplementary Fig. 2 | Detailed stratification of the 574-case zero-leakage evaluation suite.**

**a**, Heatmap of the 12 balanced strata across chain count, cofactor state, and rotatable bonds in PB-Unseen-160 ($n = 160$). **b**, Microenvironment challenge counts in AgroBench-Pose ($n = 82$, left) and experimental resolution distribution across 74 annotated structures (right). **c**, Target split (8 calibration targets, 13 unseen families, and hard negatives) and spatial depth counts in AgroBench-Mut ($n = 264$). **d**, Subtype breakdown across the four pillars of AgroBench-Mech ($n = 68$: Mech-1, 18 cross-species pairs; Mech-2, 8 microstate and 10 chiral pairs; Mech-3, 10 covalent warheads and 6 non-covalent controls; Mech-4, 5 CYP substrates, 4 heme-iron inhibitors, 1 non-heme CYP inhibitor, 4 plant GST substrates, and 2 polar GST non-substrate controls).

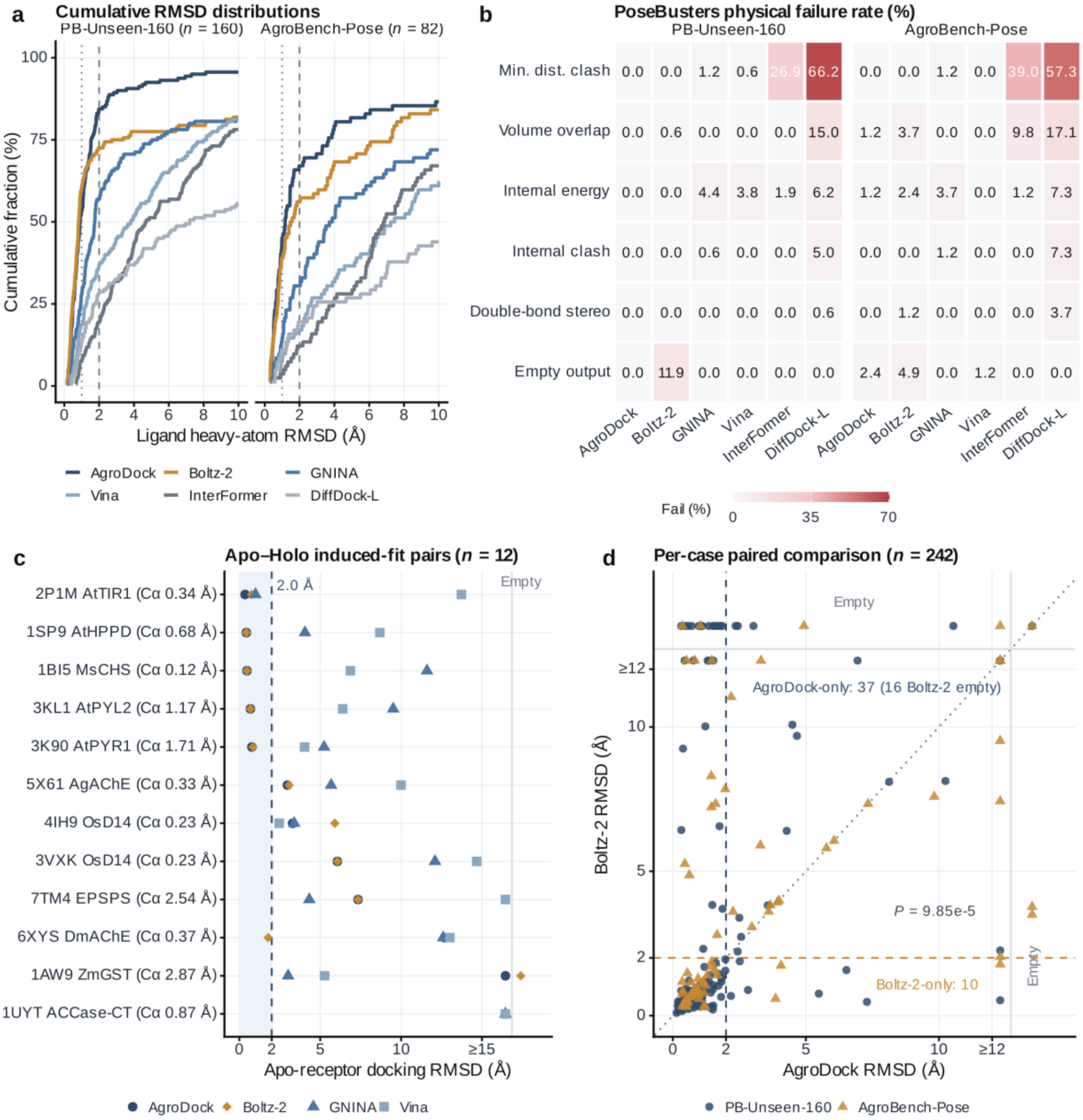


**Supplementary Fig. 3 | Supplementary accuracy curves, validity violations, and pairwise pose scatter.**

**a**, Empirical cumulative distribution functions (ECDFs) of ligand RMSD (<10.0 Å) across six engines on PB-Unseen-160 ($n = 160$) and AgroBench-Pose ($n = 82$). **b**, Heatmap of six PoseBusters failure modes (minimum protein distance clash, volume overlap, internal energy, intramolecular clash, double-bond stereochemistry, and empty output) across both pose benchmarks. **c**, Per-case Apo-receptor docking RMSD across the 12 apo–holo pairs (backbone Cα RMSD in parentheses; capped ≥15.0 Å with empty outputs shown). **d**, Paired AgroDock versus Boltz-2 RMSD scatter across 242 merged blind targets (capped ≥12.0 Å with empty margins; two-sided exact McNemar test).

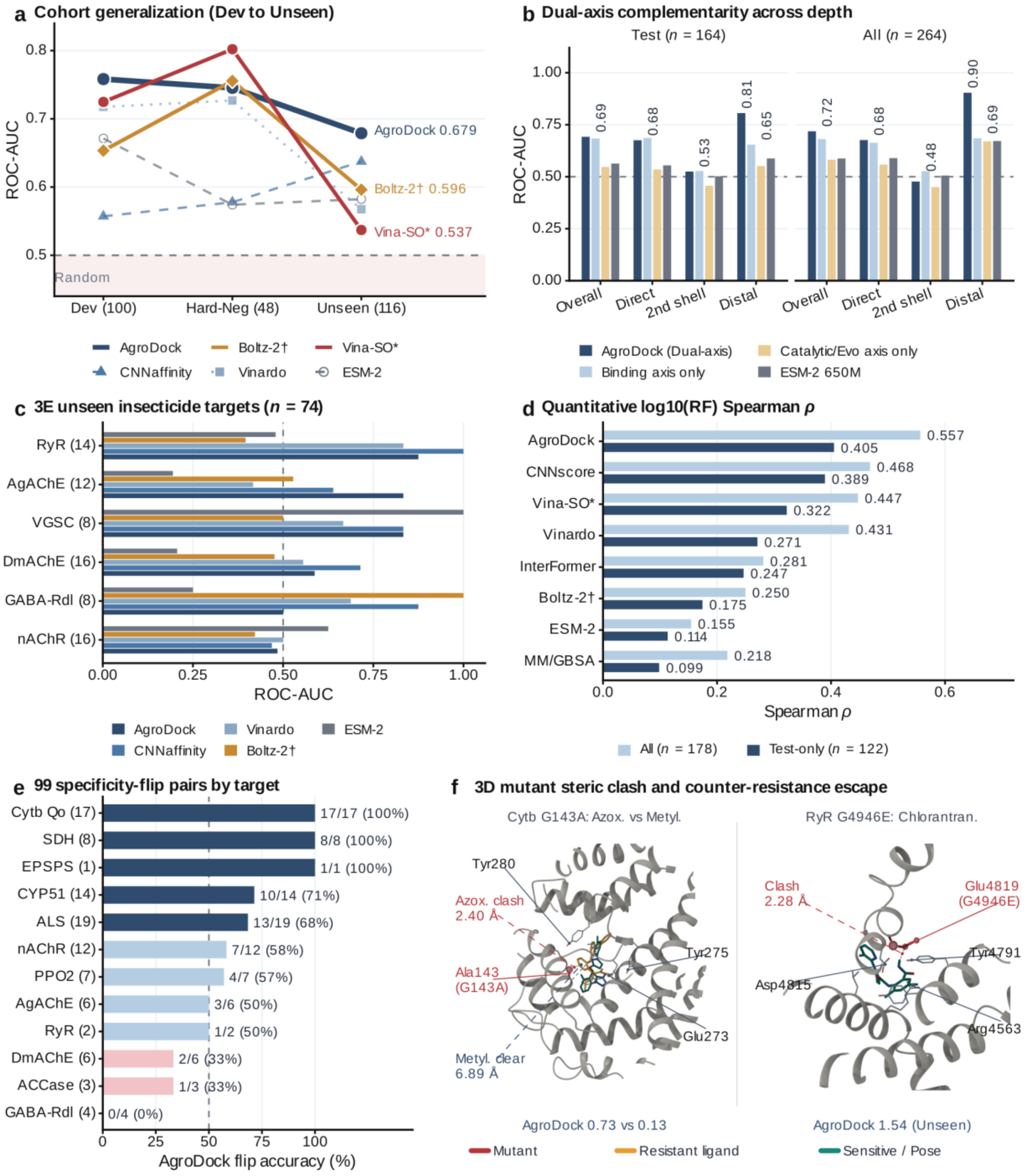


**Supplementary Fig. 4 | Cross-cohort resistance generalization, dual-axis decomposition, and 3D clash views.** **a**, ROC-AUC trajectories from Dev ($n = 100$) to Hard-Neg ($n = 48$) and Unseen ($n = 116$) across six representative methods. **b**, Orthogonal decomposition comparing dual-axis AgroDock against binding-only, evolutionary-only, and ESM-2 across depths on Test ($n = 164$) and All ($n = 264$). **c**, Per-target ROC-AUC across six unseen 3E insecticide targets ($n = 74$). **d**, Two-sided Spearman $\rho$ with log10(RF) across eight baselines on all 178 and blind 122 records. **e**, AgroDock cross-resistance inversion accuracy across 12 target families ($n = 99$ pairs). **f**, Three-dimensional clash views for Cytb G143A with azoxystrobin versus metyltetraprole (left) and unseen RyR G4946E (Glu4819) with chlorantraniliprole (right), annotating shortest heavy-atom contacts.

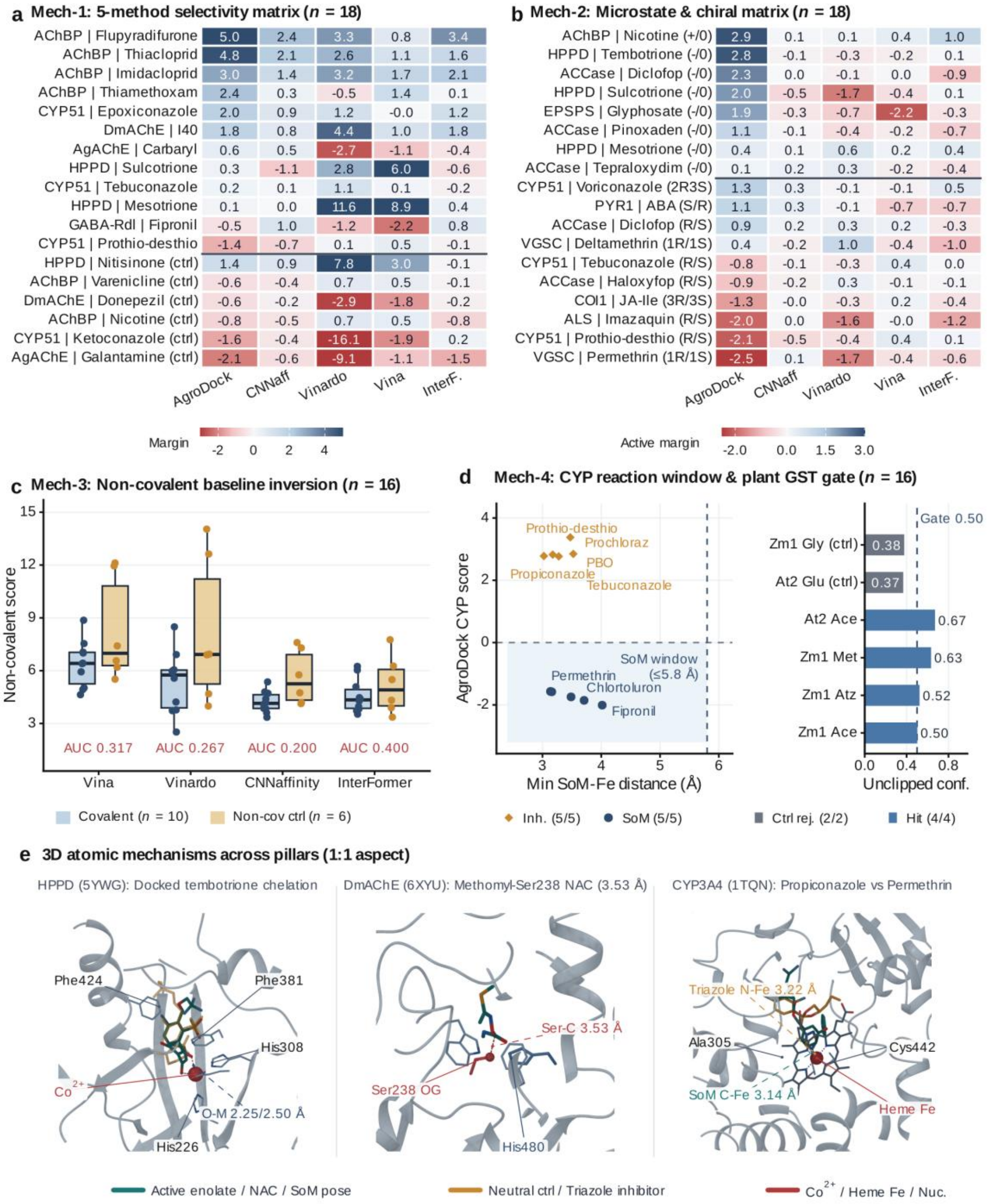



**Supplementary Fig. 5 | Case-level mechanism heatmaps, non-covalent inversion, detoxification windows, and 3D views.**

**a**, Per-case selectivity heatmaps across five methods on Mech-1 ($n = 18$). **b**, Per-case microstate (top 8) and chiral (bottom 10) heatmaps on Mech-2 ($n = 18$). **c**, Score distributions of four non-covalent engines on Mech-3 covalent warheads ($n = 10$) versus controls ($n = 6$). **d**, Heme-iron distance versus AgroDock mechanism score on 10 agricultural CYP450 cases (left; shaded region marks the ≤5.8 Å reaction window and dashed horizontal line marks the zero gate) and confidence scores on 6 plant GST cases gated at 0.50 (right). **e**, Three 1:1 structural views of tembotrione enolate docked into HPPD (PDB ID 5YWG, left), DmAChE (PDB ID 6XYU) methomyl attack on Ser238 (center), and CYP3A4 (PDB ID 1TQN) propiconazole coordination versus permethrin oxidation (right).

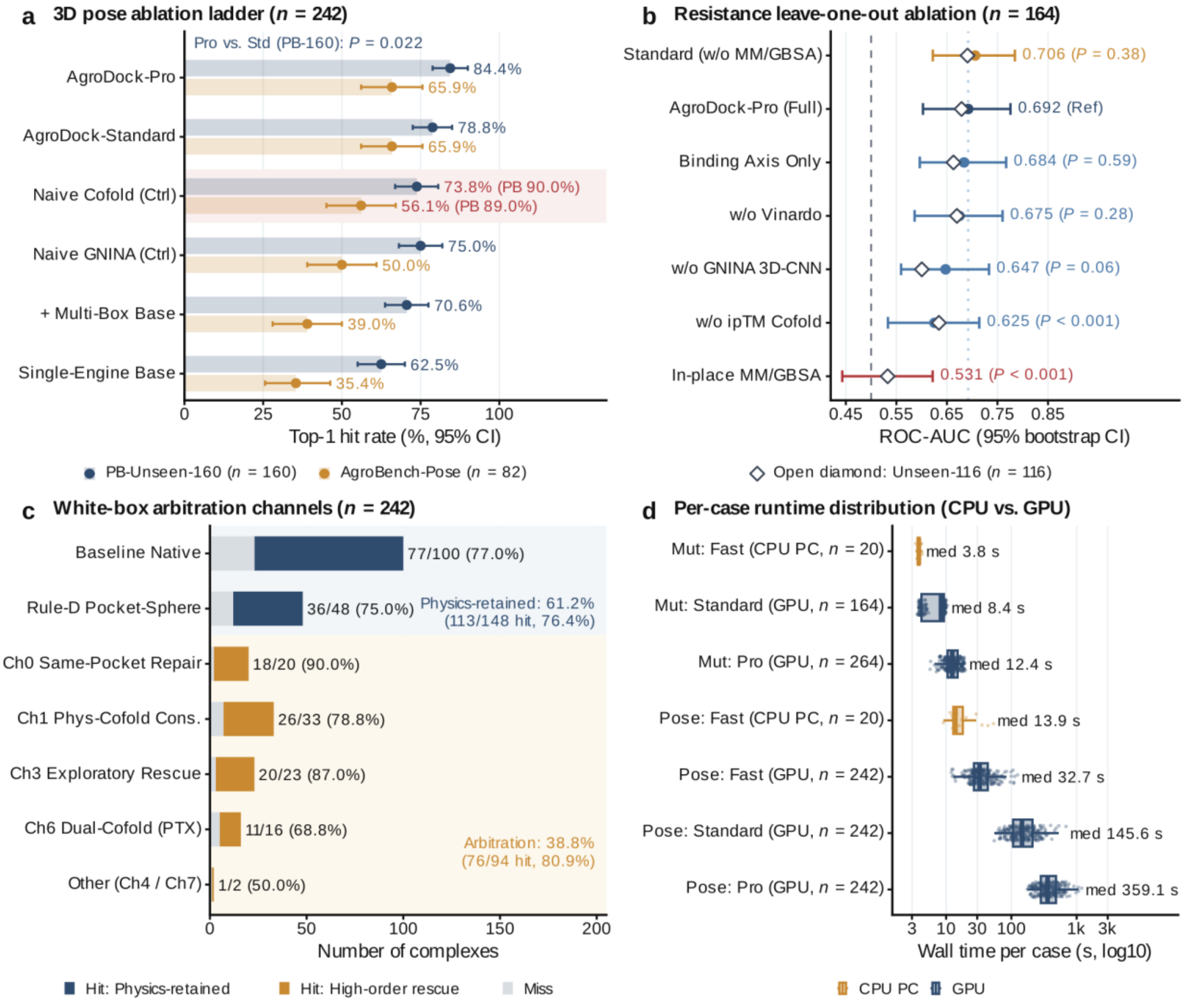



**Supplementary Fig. 6 | Controlled ablations, explicit routing channels, and per-case runtime distributions.**

**a**, Six-stage pose ablation across PB-Unseen-160 ($n = 160$) and AgroBench-Pose ($n = 82$) with 10,000-bootstrap 95% CIs and two-sided exact McNemar $P$ values. **b**, Leave-one-out mutation ablation forest plot on Test-164 ($n = 164$) with Unseen-116 overlays (diamonds) and 4,000-bootstrap paired $P$ values relative to AgroDock-Pro. **c**, Sample counts and hit compositions across seven mutually exclusive arbitration channels on 242 blind poses. **d**, Per-case runtime distributions on CPU ($n = 20$) and GPU tiers ($n = 164$, 242, or 264) showing median, IQR, and 1.5× IQR whiskers.
